# Neuron-Derived Ferritin-containing Extracellular Vesicles Reflect α-Synuclein-Induced Ferritin Degradation and Nigral Iron Burden in Parkinson’s Disease

**DOI:** 10.64898/2026.12.29.777216

**Authors:** Ling Luo, Dongning Su, Joyce S. T. Lam, Yue Huang, Junliang Yuan, Tao Feng, Zhenwei Yu

**Author notes:** Correspondence to: Zhenwei Yu, Department of Pathophysiology, Beijing Neurosurgical Institute, Capital Medical University, Beijing, China., Tao Feng, Center for Movement Disorders, Department of Neurology, Beijing Tiantan Hospital, Capital Medical University, Beijing 100070, China., Junliang Yuan, Department of Neurology, Peking University Sixth Hospital, Peking University Institute of Mental Health, NHC Key Laboratory of Mental Health (Peking University), National Clinical Research Center for Mental Disorders (Peking University Sixth Hospital), Peking University, 100191, Beijing, China. These authors contributed equally as co-first authors (Ling Luo, Dongning Su). These authors contributed equally as co-corresponding authors (Junliang Yuan, Tao Feng, Zhenwei Yu).

## Abstract

**Background:** Parkinson’s disease (PD) is characterized by α-synuclein (α-syn) aggregation and iron deposition in the substantia nigra pars compacta (SNc). While ferritin is essential for maintaining intracellular iron homeostasis, its potential dysregulation by α-syn and whether this process is reflected in peripheral blood remain unclear.

**Objectives:** To evaluate plasma neuron-derived ferritin-containing extracellular vesicles (NDFEVs) as a peripheral indicator of ferritin dysregulation in PD and to elucidate mechanisms underlying α-syn-driven iron dyshomeostasis.

**Methods:** Plasma NDFEVs were quantified using nanoscale flow cytometry in 100 PD, 49 multiple system atrophy (MSA), 20 isolated REM sleep behavior disorder (iRBD) patients, and 60 healthy controls (HCs). Brain iron deposition was evaluated using quantitative susceptibility mapping (QSM) MRI. Cellular models were utilized to assess the interaction between α-syn, ferritin, and ubiquitin-proteasome degradation pathways using co-immunoprecipitation and immunofluorescence.

**Results:** Plasma NDFEV concentrations were lower in PD than in HCs and MSA and were lower in iRBD than in HCs. In PD, lower NDFEV concentrations were moderately associated with higher SNc iron deposition and were inversely correlated with motor severity. In cellular models, α-syn perturbation was associated with reduced ferritin, increased intracellular Fe^2+^, enhanced ferritin-Itch interaction, and increased ferritin ubiquitination. Proteasome inhibition attenuated α-syn-associated ferritin loss.

**Conclusions:** NDFEVs may serve as a peripheral indicator of ferritin dysregulation and SNc iron burden in PD. Cellular data support an association between α-syn pathology, ferritin loss, proteasome-dependent degradation, and intracellular iron accumulation. The observed ferritin-Itch interaction suggests that Itch may contribute to this pathway.

## Introduction

Parkinson’s disease (PD) is a common synucleinopathy, pathologically characterized by the accumulation of misfolded α-synuclein (α-syn) in neuronal cytoplasmic inclusions.^1^ A critical hallmark accompanying this neurodegeneration is localized iron deposition in the substantia nigra pars compacta (SNc).^2, 3^ Increased iron deposition in the SNc of PD patients has been reported in both postmortem^4–6^ and quantitative susceptibility mapping (QSM) analysis.^7–9^ Excessive intracellular ferrous iron (Fe^2+^) catalyzes the production of reactive oxygen species via the Fenton reaction, thereby exacerbating oxidative stress and accelerating neuronal death.^10^ Under physiological conditions, intracellular iron homeostasis is primarily maintained by ferritin, an essential iron-storage protein that sequesters excess free iron.^11^ Consequently, investigating the dysregulation of ferritin metabolism provides a crucial entry point for understanding the mechanisms underlying pathological iron accumulation in PD.

Diagnosing PD in its early stages and differentiating it from other synucleinopathies, such as multiple system atrophy (MSA), remains clinically challenging due to the lack of reliable objective biomarkers.^12^ Recent studies have shown that neuron-derived EVs (NDEVs), commonly enriched using neuronal surface markers such as L1 cell adhesion molecule (L1CAM), offer a peripheral “window” into the central nervous system (CNS), as they can cross the blood-brain barrier and reflect CNS biochemical alterations.^13, 14^ Given the established link between abnormal ferritin function and central iron deposition,^15, 16^ quantifying ferritin-containing NDEVs (NDFEVs) in peripheral plasma may provide a biological indicator of ferritin dysregulation. However, the biological and discriminative value of NDFEV concentrations in PD and MSA has not been fully explored.

While the synergistic toxicity of α-syn pathology and iron dyshomeostasis is widely recognized,^17^ the precise molecular mechanisms by which α-syn aggregation drives SNc iron deposition remain elusive. Specifically, whether α-syn directly modulates the expression or stability of ferritin is largely unknown. Aberrant protein degradation is a core pathological event in PD. However, there is limited direct evidence clarifying whether ferritin is abnormally degraded via the ubiquitin-proteasome system under the influence of α-syn, and whether specific E3 ubiquitin ligases, such as Itch, are recruited during this process, subsequently leading to the release of toxic free iron.

In this study, we systematically investigated the clinical relevance and potential mechanisms of ferritin dysregulation in PD. We quantified plasma NDFEV concentrations using nanoscale flow cytometry in a clinical cohort comprising patients with PD, MSA, isolated REM sleep behavior disorder (iRBD), and healthy controls (HCs). To examine a central-peripheral relationship, we evaluated SNc iron deposition using quantitative susceptibility mapping (QSM) and analyzed its association with plasma NDFEV concentrations. Using *in vitro* cellular models, we further investigated an α-syn-ferritin interaction and an Itch-associated, ubiquitin-proteasome-dependent pathway of ferritin loss. Taken together, our findings support NDFEV concentrations as a potential peripheral indicator and identify a candidate mechanism linking α-syn pathology with neuronal iron dysregulation.

## Methods

### Participants

From November 2021 to October 2023, 100 patients with PD, 49 with MSA, 20 with iRBD, and 60 age- and sex-matched HCs were recruited from Beijing Tiantan Hospital, Capital Medical University. Participant selection, clinical assessments, and blood collection are provided in Supplementary Methods. Brain tissue samples were obtained from one patient with pathology-confirmed PD and three non-PD controls. The samples were rapidly flash-frozen in liquid nitrogen, embedded in optimal cutting temperature (OCT) compound, and sectioned into 5-μm-thick slices. This study was approved by the Institutional Review Board of Beijing Tiantan Hospital, Capital Medical University (Approval no. KY 2018-031-02, KY2021-146-02). Written informed consent was obtained from participants or their legal representatives.

### NDEV isolation and identification

NDEVs were isolated as described in Supplementary Methods. The isolated particles were characterized by transmission electron microscopy (TEM), nanoparticle tracking analysis (NTA) and western blotting for exosomal markers.

### Western blotting and immunoprecipitation

Western blotting and immunoprecipitation were performed according to previously reported protocols.^18^ Details are available in Supplementary Methods.

### Molecular docking analysis

Rigid protein-protein docking was performed between FTH1 (protein PDB code: 6KE2) and α-syn (protein PDB code: 1XQ8) to investigate potential interactions by using GRAMM-X (http://gramm.compbio.ku.edu/). The protein structural domains of FTH1 and α-syn were obtained from the Protein Data Bank database (http://www.rcsb.org/). PyMOL (Version 2.6) and PDBePISA (https://www.ebi.ac.uk/pdbe/pisa/) were used to investigate protein-protein interactions and further visual analysis.

### Nanoscale flow cytometry analysis

The antibodies were conjugated with fluorophores using Zenon IgG labeling kits. Details are available in Supplementary Methods.

### Electrochemiluminescent immunoassays

Ferritin concentrations in L1CAM-enriched EV preparations were quantified using electrochemiluminescent immunoassays according to the manufacturer’s instructions. The workflow is shown in Supplementary Fig. 6a, and details are provided in Supplementary Methods.

### MRI acquisition and QSM analysis

Participants included in the imaging substudy were scanned using a 3 Tesla MAGNETOM Prisma MRI system (MAGNETOM Prisma; Siemens Healthcare, Erlangen, Germany) equipped with a 64-channel phased-array head/neck coil. Three-dimensional (3D) T1 structural MRI images were obtained from PD and HCs. The flowchart of the imaging analysis steps is shown in Fig. 2a. The detailed methods of MRI data acquisition and image analysis are included in Supplementary Methods.

### Cell culture, transfection and treatments

Detailed cell culture, transfection, and treatment procedures are provided in Supplementary Methods.

### Detection of Fe^2+^

Intracellular Fe²⁺ was measured using FerroOrange (36104S, Cell Signaling Technology, MA, USA), as detailed in the Supplementary Methods.

### Immunofluorescence and iron staining

Immunofluorescence staining was performed on cells and OCT-embedded midbrain sections following standard protocols (see Supplementary Methods for details). Ferric iron was detected in adjacent serial midbrain sections using an Enhanced DAB Iron Staining Kit (G1428, Solarbio, Beijing, China) according to the manufacturer’s instructions. Images of the iron-stained sections were acquired using a Pannoramic SCAN II slide scanner (3DHISTECH).

### Quantitative real-time PCR analysis

Total RNA was extracted from cultured SH-SY5Y cells using the Spin Column Total RNA Purification Kit (DP419, TIANGEN, China). Details are provided in the Supplementary Methods.

### Statistical analysis

Statistical analyses were performed using GraphPad Prism 10 and SPSS (version 26.0; IBM, Chicago, United States). Normality of continuous variables was assessed using Shapiro-Wilk test. Group comparisons were conducted using Kruskal-Wallis test or one-way ANOVA with appropriate post hoc corrections (Dunn’s or Tukey’s) for multiple groups, and Mann-Whitney or unpaired t-test for two-group comparisons. Categorical variables are presented as frequencies and percentages and were compared using the chi-square test. Correlations were assessed using the Pearson correlation or Spearman rank correlation based on data distribution. Receiver operating characteristic (ROC) curve analysis was performed to calculate the area under the curve (AUC). Statistical significance was set at *P <* 0.05.

## Results

### Demographic and clinical features

A total of 229 participants were included in this study: 100 patients with PD, 49 patients with MSA, 20 patients with iRBD, and 60 HCs. No significant differences in age (*P* = 0.064) and sex (*P* = 0.327) were observed among the four groups. Demographic and clinical characteristics are summarized in Supplementary Table 1.

### Characterization of plasma NDEVs

We applied an immunoprecipitation protocol to isolate L1CAM-containing NDEVs from human plasma. TEM revealed typical cup-shaped structures (Supplementary Fig. 1a), and western blotting confirmed CD63 and L1CAM in NDEV preparations but not in IgG isotype-control precipitates (Supplementary Fig. 1b). NTA showed particles ranging from 0 to 400 nm, with a peak at approximately 96 nm (Supplementary Fig. 1c). In a representative subset of participants (n = 5 per group), fluorescence and scatter NTA detected no statistically significant between-group differences in mean particle size, the percentage of 50-150 nm particles, or the percentage of particles >150 nm (Supplementary Fig. 2). Given the small subset, these findings indicate that no differences were detected rather than demonstrating equivalence among groups.

### Characterization of L1CAM^+^ EVs, ferritin^+^ EVs, and L1CAM/ferritin double-positive EVs in plasma

Our nanoscale flow cytometry assay detected L1CAM^+^ EVs (NDEVs), Ferritin^+^ EVs (FEVs), and L1CAM/Ferritin double-positive EVs (NDFEVs) in reference plasma, with minimal background signals in EV-depleted plasma and IgG isotype controls (Supplementary Fig. 3a-d). Instrument performance was validated daily using standardized fluorescent beads (110 nm and 500 nm; Supplementary Fig. 3e). Assay reliability was further evaluated by measuring NDEV, FEV, and NDFEV concentrations across serial plasma dilutions (Supplementary Fig. 3f-h).

### Quantification of plasma NDEV, FEV, and NDFEV in a clinical cohort

Plasma NDEV, FEV, and NDFEV concentrations were compared among PD (n = 100), MSA (n = 49), iRBD (n = 20), and HC groups (n = 60). Representative nanoscale flow cytometry plots are shown in Fig. 1a. Plasma NDEV and NDFEV concentrations were significantly lower in PD than in MSA and HCs, whereas neither differed significantly between PD and iRBD (Fig. 1b, d). Plasma FEV concentrations did not differ significantly between PD and HCs but showed a modest increase in MSA compared with HCs (Fig. 1c). To assess whether the reduction in NDFEV concentration was attributable to the overall reduction in NDEV concentration, the NDFEV/NDEV ratio was calculated for each participant. The ratio was significantly lower in PD than in HCs (*P* = 0.0037), whereas no other pairwise comparisons were significant (Supplementary Fig. 4).

**Fig. 1.**
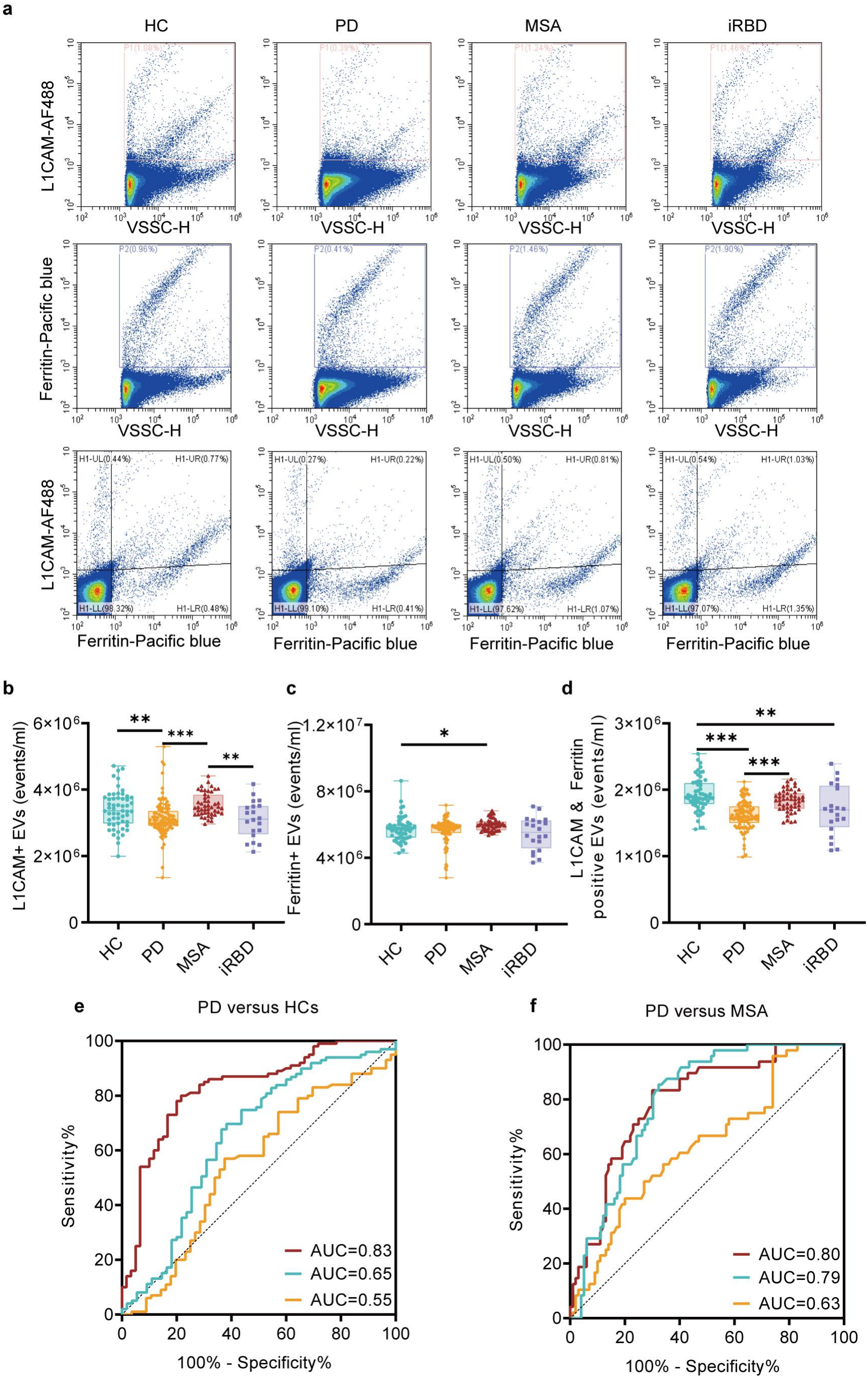
Nanoscale flow cytometry analysis of plasma NDEV, FEV, and NDFEV concentrations in the clinical cohort. (**a**) Gating strategy for detecting NDEVs, FEVs, and NDFEVs. Plasma concentrations of NDEVs (**b**), FEVs (**c**), and NDFEVs (**d**) in PD, MSA, iRBD, and HCs. ROC curves for plasma NDEV, FEV and NDFEV concentrations in differentiating PD from HCs (**e**) and MSA (**f**). Red lines indicate NDFEVs, blue lines indicate NDEVs, and yellow lines indicate FEVs. Boxes represent the interquartile range (25^th^ to 75^th^ percentiles), horizontal lines indicate medians, and whiskers extend to minimum and maximum values. PD, Parkinson’s disease; MSA, multiple system atrophy; iRBD, isolated REM sleep behavior disorder; HCs, healthy controls. *P < 0.05, \*\**P* < 0.01, and \*\*\**P* < 0.001.

ROC analysis was used to evaluate discriminative performance. For PD versus HC, the AUC was 0.83 for NDFEVs (sensitivity = 80%, specificity = 78%) and 0.65 for NDEVs (sensitivity = 69%, specificity = 61%). For PD versus MSA, the AUC was 0.80 for NDFEVs (sensitivity = 83%, specificity = 70%) and 0.79 for NDEVs (sensitivity = 85%, specificity = 67%). These moderate AUCs and the overlapping individual distributions do not support use of these measurements as stand-alone diagnostic markers.

In correlation analyses, plasma NDFEV concentrations were inversely correlated with MDS-UPDRS Part III scores (*r* = –0.3001, *P* = 0.0038; Supplementary Fig. 5a, b), whereas no significant associations were detected with the other assessed clinical variables.

### Electrochemiluminescence analysis of ferritin in NDEVs

L1CAM-enriched EV preparations were obtained from plasma samples of 67 patients with PD, 33 with MSA, 18 with iRBD, and 57 HCs, and ferritin concentrations were quantified using the Cobas electrochemiluminescence platform. The enrichment and measurement workflow is shown in Supplementary Fig. 6a, and cohort characteristics are summarized in Supplementary Table 2. Ferritin concentrations in the L1CAM-enriched EV preparations were significantly lower in PD than in HCs (Supplementary Fig. 6b).

### QSM analysis

QSM was performed in 56 patients with PD and 40 age- and sex-matched HCs to assess brain iron deposition (Supplementary Table 3). SNc QSM values were significantly higher in PD than in HCs (*P* = 0.001; Fig. 2b). In PD, plasma NDFEV concentrations were moderately and inversely correlated with SNc QSM values (Pearson *r* = −0.399, *P* = 0.006; Fig. 2c), indicating that lower NDFEV concentrations were associated with higher SNc QSM values. Ferritin concentrations in L1CAM-enriched EV preparations showed a trend toward an association with SNc QSM values, but the correlation was not statistically significant (Pearson r = –0.266, *P* = 0.180).

**Fig. 2.**
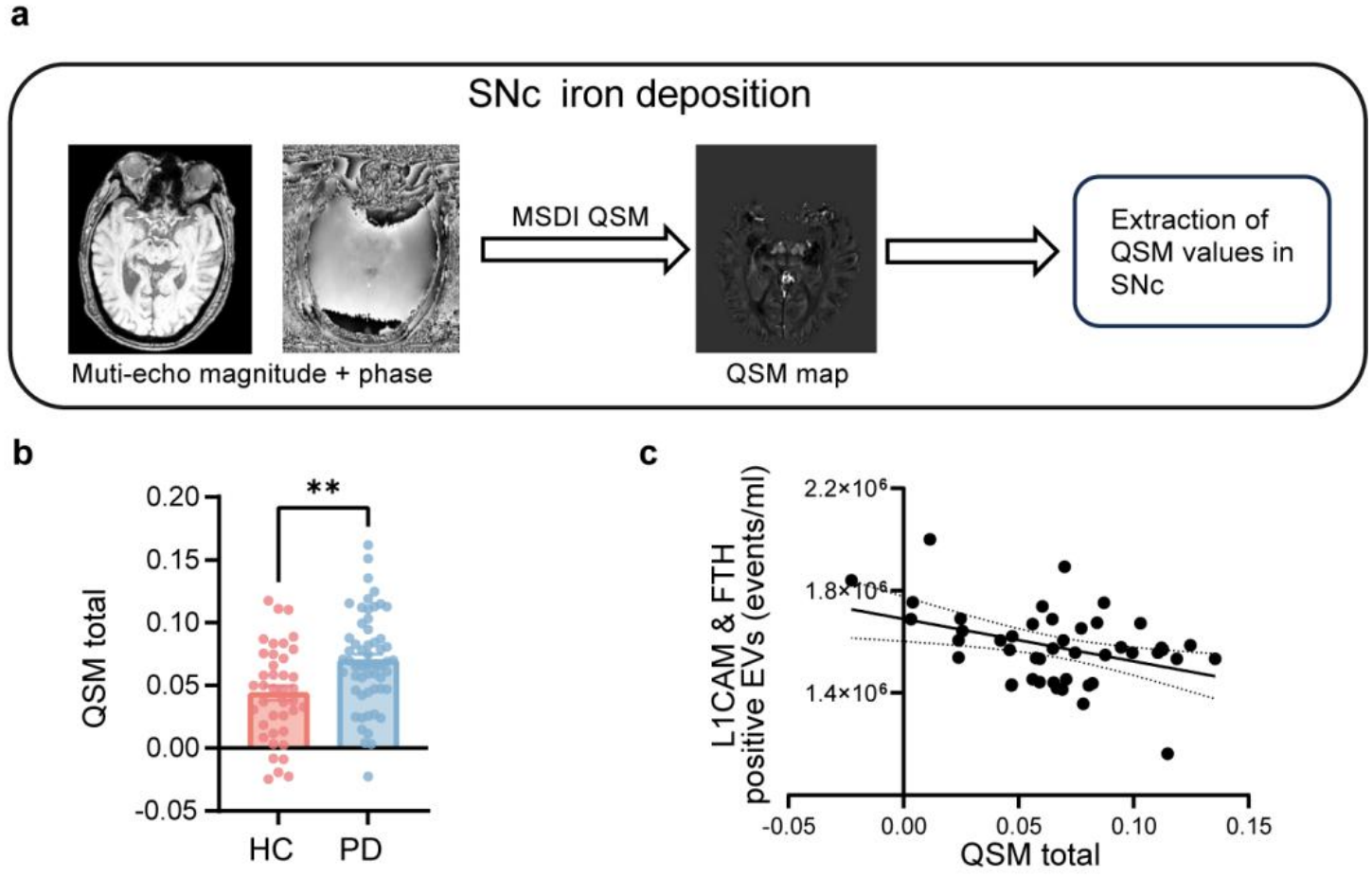
Comparison of quantitative susceptibility mapping (QSM) in the substantia nigra pars compacta (SNc). (**a**) Flowchart of the imaging analysis steps. (**b**) Comparison of QSM values between PD and HC groups. Data are presented as means ± SEM. (**c**) Pearson correlation analysis between plasma NDFEV concentrations and QSM values in PD patients (Pearson *r =* –0.399, *P* = 0.006). MSDI, multiscale dipole inversion; QSM, quantitative susceptibility mapping; PD, Parkinson’s disease; HCs, healthy controls. ** *P* < 0.01.

### α-Syn is associated with ferritin loss and increased intracellular iron

To examine ferritin alterations under α-syn-related conditions, SH-SY5Y cells were transfected with α-syn plasmids, exposed to α-syn aggregates, or treated with PD substantia nigra homogenate (Fig. 3a). Characterization of the substantia nigra homogenates in both PBS-soluble and SDS-soluble fractions was presented in Supplementary Fig. 7. The PD sample showed a prominent high-molecular-weight α-syn aggregate-reactive signal in the SDS-soluble fraction but no clear PD-specific increase in the PBS-soluble fraction. Given the inclusion of one PD donor and three non-PD controls, these observations were qualitative. Nanoscale flow cytometry showed lower FEV concentrations in conditioned medium (CM) under all three conditions than in the respective controls (Fig. 3b-d). NTA detected no statistically significant differences in overall particle concentration or mean particle size between treatment and control groups (Supplementary Fig. 8), suggesting that the reduction in FEV concentrations was not accompanied by detectable changes in overall particle release or size. Native immunoblotting showed increased aggregate-reactive α-syn signals in cells exposed to commercial α-syn aggregates or the PD SDS-soluble substantia nigra fraction compared with the respective controls. No clear PD-specific increase was detected after exposure to the PBS-soluble fraction (Supplementary Fig. 9).

**Fig. 3.**
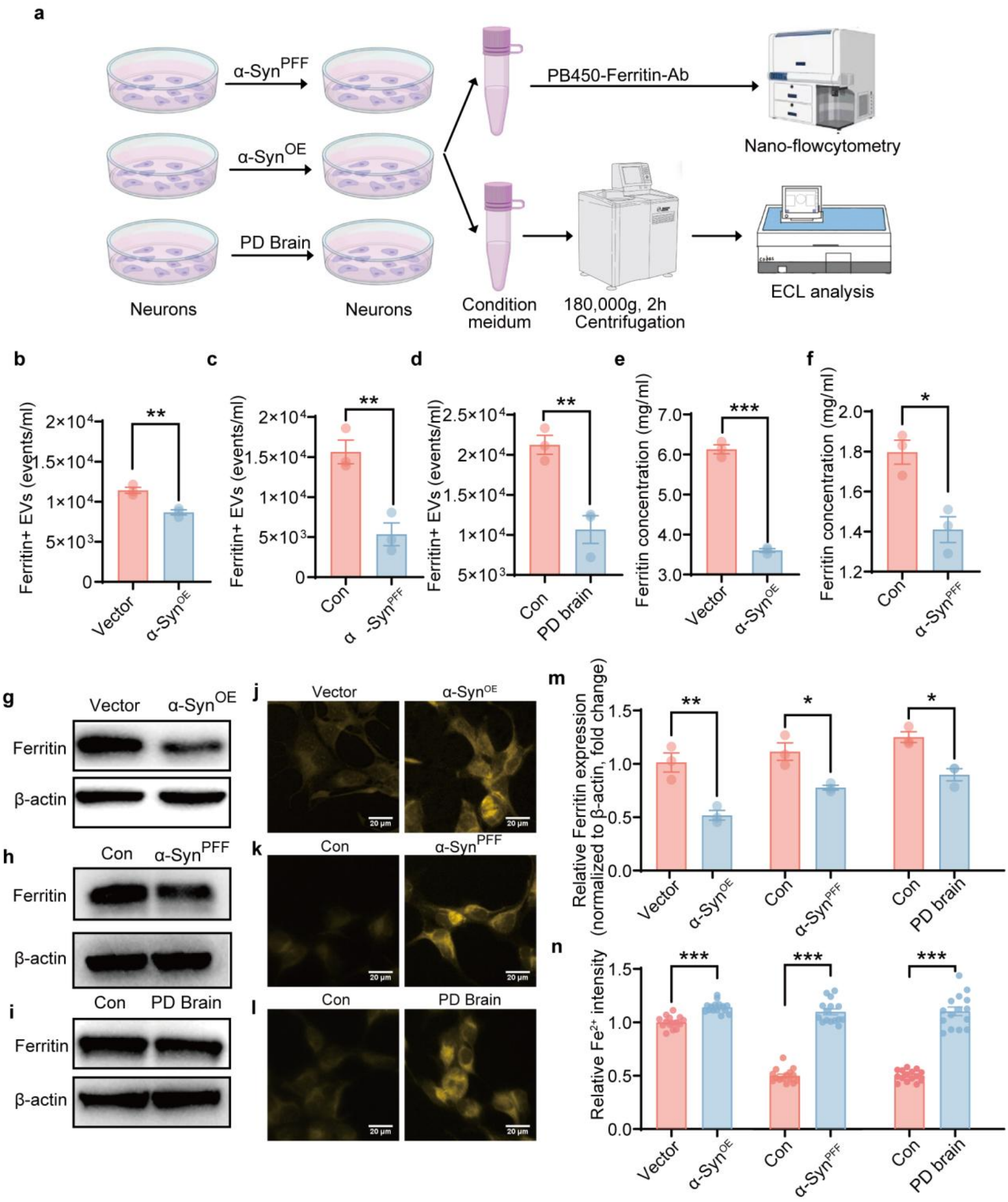
Neuron-derived FEV and ferritin changes in α-syn-related cellular models. (**a**) Schematic illustration of the experimental procedures. (**b-d**) FEV concentrations from SH-SY5Y cells overexpressing α-syn (**b**), exposed to α-syn aggregates (**c**), or treated with PD substantia nigra homogenate (**d**) for 24 hours; *n* = 3 independent biological experiments. (**e, f**) Ferritin levels in neuron-derived EVs from SH-SY5Y cells overexpressing α-syn (**e**) or exposed to α-syn aggregates (100 nM) (**f**); *n* = 3 independent biological experiments. (**g-i**) Western blotting analysis of ferritin in the SH-SY5Y cells overexpressing α-syn (**g**), exposed to α-syn aggregates (**h**), or treated with PD substantia nigra homogenate (**i**). (**j-l**) Representative FerroOrange staining images of SH-SY5Y cells overexpressing α-syn (**j**), exposed to α-syn aggregates (**k**), or treated with PD substantia nigra homogenate (**l**). (**m**) Quantification of the protein levels of ferritin in SH-SY5Y cells overexpressing α-syn, exposed to α-syn aggregates or treated with PD substantia nigra homogenate. *n* = 3 independent biological experiments. β-actin was used as an internal control. (**n**) Quantification of the relative Fe^2+^ intensity in SH-SY5Y cells overexpressing α-syn, exposed to α-syn aggregates or treated with PD substantia nigra homogenate. *n* = 15 SH-SY5Y cells from 3 independent biological experiments. Scale bars = 20 μm. Data are presented as means ± SEM. \**P* < 0.05, \*\**P* < 0.01 and \*\*\**P* < 0.001.

EVs were collected from equal volumes of SH-SY5Y CM by ultracentrifugation and resuspended in the same final volume for electrochemiluminescent ferritin measurement. Because the recovered EV fractions were not re-quantified by NTA after ultracentrifugation, the exact number of EV particles used in the assay could not be determined. EV preparations from α-syn plasmid-transfected or α-syn aggregate-treated cells had significantly lower ferritin concentrations than the respective controls (Fig. 3e, f), consistent with the direction observed in human plasma.

Intracellular ferritin was also significantly reduced in cells overexpressing α-syn, exposed to α-syn aggregates, or treated with PD substantia nigra homogenate compared with the respective controls (Fig. 3g-i, m). FerroOrange fluorescence, reflecting intracellular Fe^2+^, was significantly higher under each of these conditions than in the respective controls (Fig. 3j-l, n). These findings are consistent with an association between α-syn perturbation, reduced cellular ferritin, and increased intracellular Fe^2+^ in these models. To determine whether ferritin loss contributes to α-syn-associated intracellular Fe²⁺ accumulation, we overexpressed ferritin in SH-SY5Y cells overexpressing α-syn or exposed to α-syn aggregates. Ferritin overexpression significantly attenuated the increase in intracellular Fe²⁺ in both models (Supplementary Fig. 10).

### Interaction between α-syn and ferritin

To assess the association between α-syn and ferritin, SH-SY5Y cells were transfected with an α-syn plasmid. Reciprocal co-immunoprecipitation supported an interaction between α-syn and ferritin (Fig. 4a, b). Immunofluorescence showed co-localization of α-syn and ferritin in SH-SY5Y cells and in cerebral cortical and midbrain sections (Fig. 4c and Supplementary Fig. 11a-c). Ferritin and Ser129-phosphorylated α-syn also co-localized in SH-SY5Y cells exposed to substantia nigra homogenate from the postmortem PD case (Fig. 4d). Moreover, qualitatively weaker ferritin immunoreactivity, together with the co-localization of Ferritin and α-syn aggregates, was observed in the PD patient-derived midbrain sections compared to those from non-PD controls (Fig. 4e). Enhanced DAB iron staining of an adjacent serial midbrain section from the PD case showed ferric iron deposits in regions spatially corresponding to areas with abundant α-syn aggregates and relatively weak ferritin immunoreactivity (Supplementary Fig. 12).

**Fig. 4.**
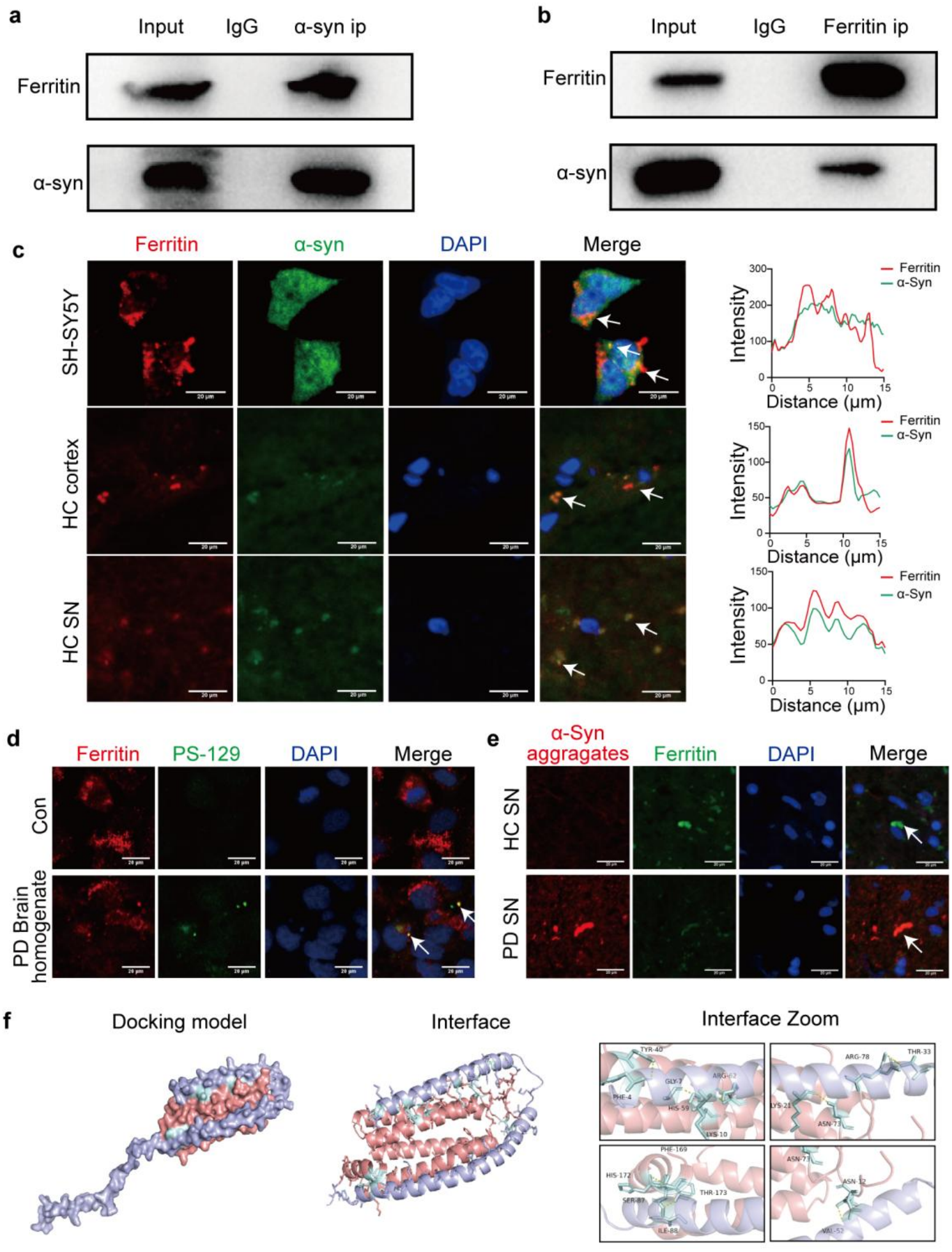
Interaction between α-syn and ferritin. (**a, b**) Reciprocal co-immunoprecipitation analysis supporting an interaction between ferritin and α-syn. (**c**) Representative fluorescence images of ferritin (red) and α-syn (green) in SH-SY5Y cells and cerebral cortical and midbrain sections from non-PD controls. Corresponding co-localization profiles are shown in the right panels. (**d**) Representative fluorescence images of ferritin (red) and Ser129-phosphorylated α-syn (green) in SH-SY5Y cells exposed to substantia nigra homogenate from the PD patient. (**e**) Representative fluorescence images of aggregated α-syn (red; MJFR14) and ferritin (green) in brain sections from the PD patient and non-PD controls. Arrows indicate areas of colocalization. Scale bar = 20 μm. (**f**) Docking model and putative interface residues between ferritin and α-syn (ferritin, pink; α-syn, purple). Cyan highlights interface residues, and yellow indicates putative interaction bonds. The docking model is computational and does not establish direct biophysical binding.

Because neuromelanin and other pigments may contribute to autofluorescence in brain sections, secondary-antibody-only controls were used to assess background signal. The staining patterns supported antibody-specific α-syn and ferritin signals, although weak background fluorescence remained in the no-primary-antibody controls (Supplementary Fig. 13).

Next, we performed rigid protein-protein docking analysis of ferritin and α-syn. As shown in Fig. 4f and Supplementary Table 4, ferritin and α-syn formed hydrogen bonds through amino acid residue sites such as TYR 40-PHE 4 and ASN 73-LYS 21, resulting in a predicted docking model.

Taken together, these findings support an association between α-syn and ferritin and suggest that α-syn may influence ferritin stability. Co-immunoprecipitation, co-localization, and molecular docking do not by themselves establish direct biophysical binding.

### α-Syn is associated with Itch-ferritin interaction and proteasome-dependent ferritin degradation

To examine the mechanism underlying α-syn-associated ferritin downregulation, we first assessed whether α-syn overexpression altered ferritin transcription. SH-SY5Y cells transfected with α-syn or empty vector showed comparable ferritin mRNA levels by qPCR (Supplementary Fig. 14), suggesting that transcriptional regulation was not the primary mechanism.

We next investigated potential post-translational regulation by assessing ferritin protein stability. Treatment with cycloheximide, which blocks new protein synthesis revealed time-dependent ferritin degradation in SH-SY5Y cells. Notably, co-treatment with the proteasome inhibitor MG132 (10 μM) significantly attenuated this degradation (Fig. 5a, b), indicating that ferritin is at least partially regulated through ubiquitin-proteasome system-mediated proteolysis.

**Fig. 5.**
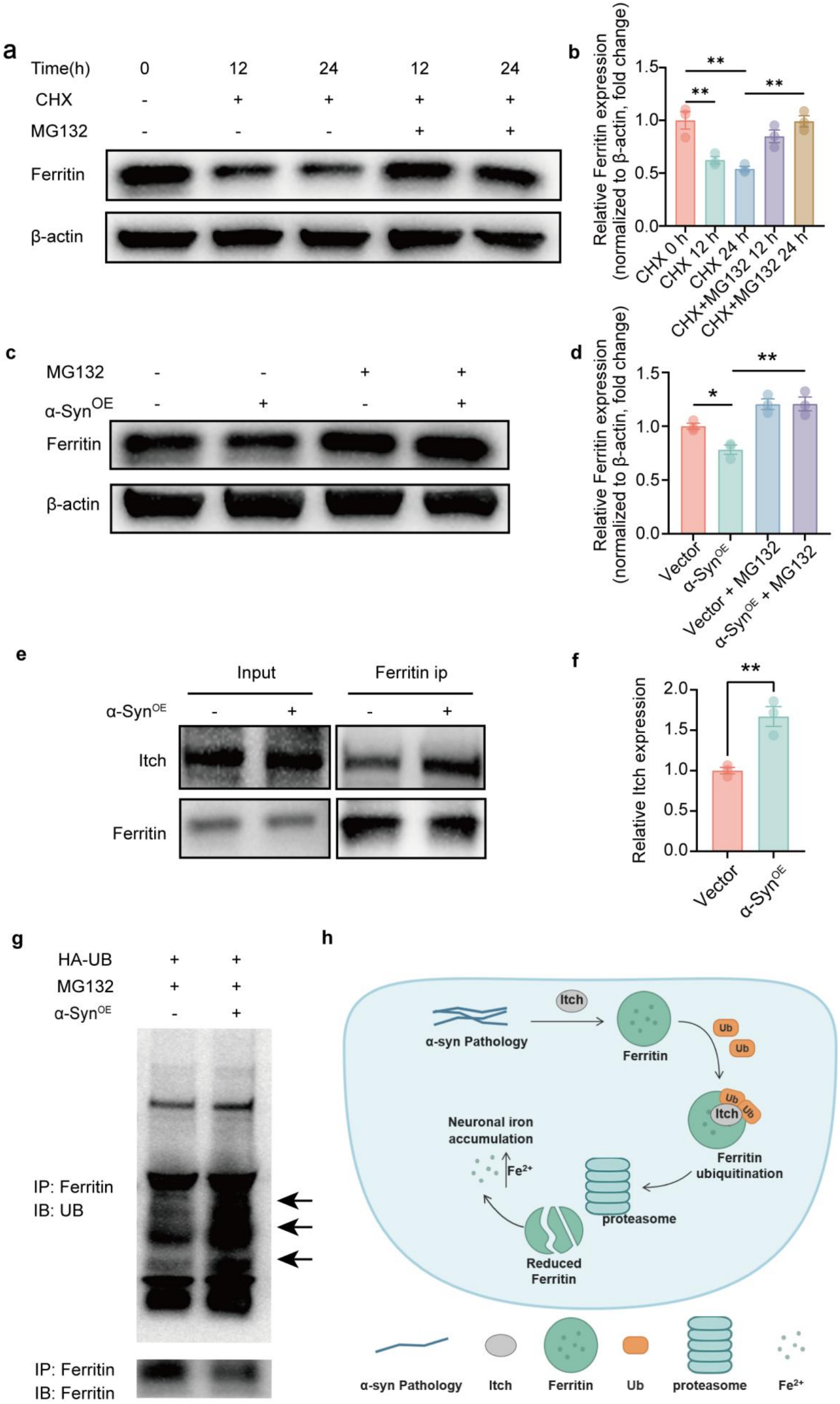
α-Syn is associated with Itch-ferritin interaction and proteasome-dependent ferritin degradation. (**a, b**) Ferritin expression in SH-SY5Y cells treated with CHX (20 μM), with or without MG132 (10 μM), for 0-24 h, with corresponding quantification; *n* = 3 independent biological experiments. β-actin was used as an internal control. (**c, d**) Ferritin expression in α-syn-overexpressing SH-SY5Y cells treated with or without MG132 (10 μM) for 24 h, with corresponding quantification; *n* = 3 independent biological experiments. (**e, f**) Co-immunoprecipitation analysis of ferritin and Itch in SH-SY5Y cells with or without α-syn overexpression, with corresponding quantification; *n* = 3 independent biological experiments. (**g**) Co-immunoprecipitation analysis of ferritin ubiquitination in SH-SY5Y cells with or without α-syn overexpression in the presence of HA-ubiquitin and MG132 (10 μM). (**h**) Working model in which Itch may contribute to ferritin ubiquitination and proteasomal turnover during α-syn perturbation. The model does not establish that Itch is required. Data are presented as means ± SEM. \**P* < 0.05 and \*\**P* < 0.01.

In α-syn-overexpressing SH-SY5Y cells, MG132 attenuated the reduction in intracellular ferritin (Fig. 5c, d) and in Ferritin-positive EV concentrations (Supplementary Fig. 15), paralleling the restoration of intracellular ferritin after proteasome inhibition. α-Syn overexpression was also associated with enhanced Itch-ferritin interaction (Fig. 5e, f) and increased ferritin ubiquitination (Fig. 5g). Similarly, in SH-SY5Y cells exposed to α-syn aggregates, MG132 attenuated the reduction in intracellular ferritin, while α-syn aggregate exposure increased ferritin ubiquitination (Supplementary Fig. 16). Furthermore, Itch knockdown attenuated the α-syn-induced reduction in ferritin expression in both overexpression and aggregate-treated SH-SY5Y cells (Supplementary Fig. 17). Fig. 5h presents a working model in which Itch may contribute to ferritin ubiquitination and proteasomal turnover during α-syn perturbation. The increase in Itch-ferritin interaction was modest but reproducible across three independent experiments.

## Discussion

This study provides clinical, neuroimaging, and *in vitro* evidence linking α-syn pathology with altered ferritin handling and iron dyshomeostasis in PD. Plasma NDFEV concentrations were reduced in PD and were moderately and inversely correlated with SNc QSM values. In cellular models, the principal mechanistic observation is an α-syn-associated increase in the Itch-ferritin interaction and ferritin ubiquitination, together with attenuation of ferritin loss by proteasome inhibition.

The pursuit of reliable peripheral indicators for synucleinopathies remains challenging. Our data suggest that NDFEV concentrations capture aspects of central disturbances in neuronal ferritin handling. NDFEV concentrations were also lower in iRBD than in HCs, suggesting that alterations in NDFEVs occur early in the disease, although the NDFEV/NDEV ratio did not differ between these groups. The moderate AUCs (0.80-0.83) and overlapping individual distributions limit use of these measurements as stand-alone diagnostic biomarkers. They may instead provide peripheral indicators of altered ferritin handling and central iron dysregulation. A previous study reported elevated ferritin in L1CAM-enriched EV preparations from PD patients.^20^ Differences in EV isolation, L1CAM-based enrichment, ferritin detection, normalization, cohort characteristics, and the distinction between double-positive EV event counts and total ferritin content may contribute to the discrepant findings. These methodological differences highlight the need for standardized workflows.

Because NDEV concentrations were also reduced, changes in absolute NDFEV concentrations may partly reflect changes in overall L1CAM-positive EV abundance. In PD, the lower NDFEV/NDEV ratio indicates that the NDFEV reduction was not fully explained by the NDEV reduction. In iRBD, the ratio did not differ from HCs, so the data do not provide additional evidence of a selective reduction in the ferritin-positive NDEV fraction. Potential explanations for lower NDEV concentrations include altered EV biogenesis or release, L1CAM presentation, EV clearance, and assay-related factors.

The observed central-peripheral association provides a rationale for further study of blood-derived vesicles in relation to brain iron status. Consistent with previous literature,^7–9^ QSM showed higher SNc susceptibility values in PD, and these values were moderately and inversely correlated with plasma NDFEV concentrations. This association is consistent with, but does not prove, the possibility that reduced intracellular ferritin availability limits its vesicular packaging. NDFEV concentrations may therefore reflect aspects of central iron dysregulation rather than serve as a direct surrogate for its severity.

Ferritin concentrations in L1CAM-enriched EV preparations showed a nonsignificant trend with SNc QSM values. This difference from NDFEV concentrations may reflect that the electrochemiluminescence assay measures total ferritin in the entire enriched preparation, whereas NDFEV analysis specifically quantifies L1CAM/ferritin double-positive EVs. Moreover, QSM reflects nigral magnetic susceptibility from regional iron accumulation, rather than ferritin alone. Accordingly, the observed trend should be considered exploratory and requires confirmation in a larger independent cohort.

Our mechanistic findings extend the framework of α-syn-iron interactions and ferritin ubiquitination. Whereas prior work has emphasized the effects of iron on α-syn aggregation, our cellular data are consistent with the possibility that α-syn perturbation acts upstream of ferritin loss and increased intracellular Fe^2+^. However the role of the Itch-associated ferritin degradation pathway in α-syn-induced iron dysregulation requires further validation in more physiologically relevant neuronal models. Notably, both α-syn overexpression and exposure to exogenous α-syn aggregates increased ferritin ubiquitination, while MG132 attenuated ferritin loss in both models, suggesting a shared downstream pathway involving ubiquitination and proteasomal degradation. Soluble α-syn species, potentially including monomers and/or oligomers, may contribute to this effect in the overexpression model. However, the precise contributions of individual α-syn species remain to be determined.

These observations may inform future studies of more targeted approaches to iron homeostasis. Although deferiprone reduced nigral iron deposition, it did not slow PD progression in a Phase II trial.^21^ Potential explanations include nonspecific effects on iron-dependent processes, including dopamine synthesis.^22^ Whether modulation of the Itch-ferritin interaction or ferritin turnover has therapeutic value remains to be established in more physiologically relevant models.

A noteworthy observation in our clinical data is the disparate trajectory of vesicle profiles between PD and MSA. While PD patients exhibited a significant reduction in NDFEVs, in a recent study, MSA patients showed a significant decrease in oligodendrocyte-derived ferritin-containing EVs (ODFEVs) rather than NDFEVs.^23^ This discrepancy likely reflects the distinct cellular basis of α-syn pathology in these two synucleinopathies.^24^ In PD, α-syn aggregates primarily in neurons, which are the source of NDEVs. In contrast, MSA is characterized by glial cytoplasmic inclusions predominantly within oligodendrocytes. This cell-type specificity may lead to divergent EV secretion profiles and ferritin metabolic fates.

Several limitations warrant consideration. First, brain iron accumulation is not specific to PD; therefore, the findings implicate altered ferritin handling as one component of PD pathobiology rather than a disease-specific diagnostic marker. The cross-sectional cohort also requires longitudinal validation, particularly for iRBD phenoconversion. Second, mechanistic experiments were performed primarily in SH-SY5Y cells, which differ from primary human dopaminergic neurons and iPSC-derived models. Although non-PD substantia nigra homogenate served as the control, human brain homogenates contain multiple bioactive components and may vary between donors. Thus, the observed effects cannot be attributed specifically to α-syn, although the concordant findings in the α-syn overexpression and aggregate models provide complementary support. Moreover, the mechanism underlying ferritin reduction in the PD substantia nigra homogenate model was not directly investigated. Co-immunoprecipitation, co-localization, and molecular docking support an α-syn-ferritin association but do not establish direct biophysical binding. Third, the neuronal specificity of L1CAM-based EV enrichment remains controversial. L1CAM may exist in soluble form in plasma and is not exclusively expressed by neurons; therefore, contributions from non-neuronal or peripheral sources cannot be excluded. Fourth, the postmortem tissue analysis was limited to one pathology-confirmed PD case and three non-PD controls. Given the limited number of donors, these observations require confirmation in a larger cohort of neuropathologically characterized PD cases and non-PD controls. Finally, altered EV biogenesis, release, L1CAM presentation, clearance, or other assay-related factors may also contribute to the reduced circulating NDEV and NDFEV concentrations.

In conclusion, plasma NDFEV concentrations may provide a peripheral indicator of altered ferritin handling and SNc iron burden in PD. The cellular findings support an association among α-syn perturbation, proteasome-dependent ferritin loss, increased intracellular Fe^2+^, and enhanced Itch-ferritin interaction. Further studies are required to establish direct binding, determine whether Itch and ferritin loss are causally required, and validate the clinical and biological relevance of NDFEVs in independent longitudinal cohorts.

## Acknowledgements

The authors gratefully acknowledge the support of the participants for taking part in this study.

## Authors’ Roles

(1) Research Project: A. Conception, B. Design, C. Execution; (2) Statistical Analysis: A. Design, B. Execution, C. Review and Critique; (3) Manuscript: A. Writing of the First Draft, B. Review and Critique.

L.L: 1A, 1B, 1C, 2A, 2B, 3A

D.S: 1A, 1B, 2C, 3B

J.S.T.L: 2C, 3B

Y. H: 1C

J.Y: 3B

T. F: 1A, 1B, 2C, 3B

Z.Y: 1A, 1B, 2A, 2C, 3B

## Data availability

Data relevant to this study can be obtained from the corresponding author on reasonable request.

