## Supplemental Files for "Neuron-Derived Ferritin-containing Extracellular Vesicles Reflect α-Synuclein-Induced Ferritin Degradation and Nigral Iron Burden in Parkinson’s Disease"

### Supplementary Information

#### Supplementary methods

##### Subjects and clinical evaluations

All patients with PD met the International Parkinson and Movement Disorder Society Clinical Diagnostic Criteria.[1] The diagnosis of 'possible' or 'probable' MSA was based on the 2022 diagnostic criteria.[2] Patients with iRBD met the International Classification of Sleep Disorders-3 criteria and were confirmed by polysomnography.[3] Diagnoses for all patients were independently verified by three board-certified senior neurologists. Patients with PD, MSA, and iRBD underwent clinical assessments that included the Movement Disorder Society-Unified Parkinson’s Disease Rating Scale Part III (MDS-UPDRS Part III), Mini-Mental State Examination (MMSE), Montreal Cognitive Assessment (MoCA), Hamilton Anxiety Scale (HAMA), Hamilton Depression Scale (HAMD), Epworth Sleepiness Scale (ESS), Pittsburgh Sleep Quality Index (PSQI), and REM Sleep Behavior Disorder Screening Questionnaire (RBDSQ).

##### Blood collection and sample preparation

Venous blood samples were collected from all participants in the morning following an overnight fast. Blood was collected into BD Vacutainer® EDTA-coated tubes and centrifuged at 1,500 × g for 10 min at 4 ℃ to separate the plasma, followed by a second centrifugation at 12,000 × g for 10 min at 4 ℃ to remove cell debris. The supernatant was transferred to a new tube and stored at -80 ℃ until analysis. The reference plasma was prepared by pooling equal volumes of plasma samples from 30 patients with PD. EV-depleted plasma was generated with an extra ultracentrifugation at 180,000 × g and 4 ℃ for 2 h, followed by collection of the supernatant.

#### Isolation of neuron-derived EVs

Total plasma EVs were isolated via ultracentrifugation at 180,000 × g for 2 h at 4 ℃ (Beckman Coulter Optima XE-100, USA). The EV pellets were then resuspended in 1000 μL phosphate-buffered saline (PBS). Next, 2 μg of anti-L1 cell adhesion molecule (L1CAM) (ab80832, Abcam, Cambridge, UK) was mixed with the resuspended EV pellets and incubated overnight at 4 ℃ with continuous rotation. Then, protein A/G agarose beads (sc-2003, Santa Cruz Biotechnology, Dallas, United States) were combined with the antibody-protein complex and incubated for 3 h with continuous rotation at 4 ℃. The EVs were subsequently extracted from the beads using 70 μL of glycine buffer (0.1 M, pH = 3), and then neutralized with 5 μL of Tris buffer (1 M, pH = 7).

#### Transmission electron microscopy

A 5-μL aliquot L1CAM-containing NDEVs was applied to the 200-mesh copper grids and stained with filtered 1% uranyl acetate for 1 min at room temperature (RT). Excess uranium acetate solution was removed by gentlyblotting the grid edge with absorbent paper. The grid was briefly rinsed with a drop of water for 2 minutes and then allowed to dry at RT for 5 minutes. Images were acquired using a Hitachi H-7650 TEM operated at an accelerating voltage of 80 kV.

#### Fluorescence and scatter nanoparticle tracking analysis

Mouse monoclonal anti-L1CAM antibody (ab80832, Abcam, Cambridge, UK) was labeled using the Zenon Alexa Fluor 488 Mouse IgG1 Labeling Kit (Z25002, Thermo Fisher Scientific, MA, USA) according to the manufacturer’s instructions. Briefly, 5 μL of Component A was mixed with 1 μg of anti-L1CAM antibody and incubated for 15 min at room temperature. Subsequently, 5 μL of Component B was added, and the mixture was incubated for an additional 5 min protected from light. Human plasma samples were centrifuged at 12,000 × *g* for 15 min at 4 °C to remove cellular debris and large particles. For each participant, 5 μL of clarified plasma supernatant was incubated with 0.25 μg of Alexa Fluor 488-labeled anti-L1CAM antibody for 30 min at room temperature protected from light. Samples were diluted in filtered PBS at a ratio of 5 μL plasma supernatant to 1 mL PBS before fluorescence nanoparticle tracking analysis. Measurements were performed using a NanoSight NS300 system (Malvern Panalytical, UK) equipped with a 488-nm laser and an Alexa Fluor 488-compatible fluorescence filter.

#### ZetaView nanoparticle tracking analysis

10 μL of intact L1CAM-containing NDEVs were diluted in 1 × PBS for NTA analysis using ZetaView (Particle Metrix, Germany). Four cycles were performed by scanning

11 cell positions each and capturing 30 frames per position under the following settings: Focus: autofocus; Camera sensitivity for all samples: 70; Shutter: 70. After capture, the videos were analysed by the in-built ZetaView Software 8.04.02 with specific analysis parameters: Maximum area: 1000, Minimum area 5, Minimum brightness: 20.

#### Western blotting and immunoprecipitation

Western blotting was performed following a standard protocol.[4] EV samples were resuspended in 1 × loading buffer and separated by SDS-PAGE (120 V, 1 h) before transfer to nitrocellulose membranes. After blocking with 5% non-fat milk, membranes were incubated with primary antibodies overnight at 4 ℃, washed three times with Tris-buffered saline containing Tween-20 (Solarbio, T1082, China; 10 min each), and incubated with HRP-conjugated secondary antibodies for 2 h at room temperature. Images were acquired using a Bio-Rad ChemiDoc $XRS^+$ system. Primary antibodies included anti-human L1CAM (1:1000, ab80832, Abcam, Cambridge, UK), anti-CD63 (1:1000, 52090S, Cell Signaling Technology, MA, United States), anti-ferritin (1:50, sc-376594, Santa Cruz Biotechnology, CA, United States), anti-α-syn [MJFR1] (1:1000, ab138501, Abcam, Cambridge, UK), anti-Flag (1:1000, F3165, Sigma-Aldrich, United States), anti-HA (1:100, H1003, LABLEAD, China), anti-Itch (1:1000, 12117, Cell Signaling Technology, MA, United States), and anti-β-actin (1:1000, A5316, Sigma-Aldrich, United States).

For immunoprecipitation, 500 μg (total protein) of cell lysates were incubated with anti-α-syn [MJFR1] (ab138501, Abcam, Cambridge, UK), anti-ferritin (sc-376594, Santa Cruz Biotechnology, CA, United States), anti-HA (H1003, LABLEAD, China), anti-flag (F3165, Sigma-Aldrich, United States), anti-Itch (12117, Cell signaling Technology, MA, United States) overnight at 4 ℃. Following the addition of 40 μL of magnetic beads (HNM-25-1000, LABLEAD, China), the samples were incubated with rotation at 4 ℃ for 2 h. The beads were subsequently washed three times with RIPA lysis buffer (C1053, APPLYGEN, China), and bound proteins were eluted using 1 × loading buffer for Western blotting analysis.

#### Characterization of aggregate-associated α-syn in brain homogenates

Substantia nigra tissues from one pathology-confirmed PD patient and three non-PD controls were sequentially extracted to obtain PBS-soluble and PBS-insoluble/SDS-soluble fractions. Tissues were homogenized in ice-cold PBS and centrifuged at 12,000 × g for 15 min at 4 ℃. The supernatant was collected as the PBS-soluble fraction. The remaining pellet was homogenized in 1% SDS-containing buffer and centrifuged at 12,000 × g for 15 min at 4 ℃; the resulting supernatant was collected as the SDS-soluble fraction. Protein concentrations were determined using a BCA assay, and equal amounts of total protein (20 μg) were analyzed. Proteins were separated on NativePAGE™ Novex® 4-16% Bis-Tris gels (Thermo Fisher Scientific), transferred to PVDF membranes, and immunoblotted with the aggregate-selective α-syn antibody MJFR14 (1:1000, ab209538, Abcam, Cambridge, UK). Signals were detected using an e-BLOT Touch Imager (e-BLOT Life Science, Shanghai, China).

#### Nanoscale flow cytometry analysis

The antibodies were conjugated with fluorophores using Zenon IgG labeling kits. The L1CAM monoclonal antibody (ab80832, Abcam, Cambridge, UK) was labeled using the Zenon Alexa Fluor 488 mouse IgG1 labeling kit (Z25002, Thermo Fisher Scientific, MA, United States) and the ferritin monoclonal antibody (sc-376594, Santa Cruz Biotechnology, CA, United States) was labeled using the Zenon Pacific Blue Mouse IgG2a Labeling Kit (Z25156, Thermo Fisher Scientific, MA, United States), according to the manufacturer's protocol. Briefly, 5 μL of Component A (Labeling Kit) was mixed with 1 μg of antibody and incubated at room temperature for 15 min. Subsequently, 5 μL of Component B was added to the mixture and incubated for 5 min under light-protected conditions. For each participant, 5 μL of plasma was incubated with 0.2 μg of fluorophore-conjugated L1CAM antibody for 30 min at room temperature under light protection. Then, 0.2 μg of fluorophore-conjugated ferritin antibody was added to each plasma sample and incubated for an additional 30 min. Following incubation, samples were diluted 1:40 in PBS. EVs were analyzed using nanoscale flow cytometry (Cytoflex S platform, Beckman Coulter, Milano, Italy) under the Violet Side Scatter Height (VSSC-H) mode for the detection of small vesicles (<500 nm). The gating strategy was set up based on IgG isotype controls and blank controls. The Apogee Mix (catalog no. 1493, UK), containing 110- and 500-nm green fluorescent polystyrene beads, was used for daily standardization.

#### Electrochemiluminescent immunoassays

Plasma samples (>300 μL) were thawed on ice and sequentially centrifuged (1,500 × g, 15 min and 12,000 × g, 10 min; 4 ℃), after which the supernatant was diluted 1:3 with PBS (pH 7.4). For NDEV enrichment, 900 μL diluted plasma was incubated with 2 μg biotinylated anti-CD171 antibody (AB_2043813, Thermo Fisher Scientific, MA, United States) under gentle rotation (4 ℃, overnight), followed by an addition of 50 μL Dynabeads M-270 Streptavidin (60305, Thermo Fisher Scientific, MA, United States) and further rotation (4 ℃, 2 h). Beads were washed (3 times with 0.1% Bovine Serum Albumin/PBS), transferred to a new tube, and lysed in 110 μL 1% Triton X-100/PBS (15 min shaking, RT). Lysates were magnetically separated (DynaMag-2, Thermo Fisher Scientific, MA, United States), and ferritin levels in NDEVs (~300 μL plasma equivalent) were quantified via Cobas e411 (Roche Diagnostics, Germany) using the Elecsys ferritin assay (03737551190, Roche Diagnostics, Germany). Clinical samples (PD, MSA, iRBD, HCs) were processed in balanced batches to minimize variability.

#### Conditioned-medium EV analysis

For cellular ferritin measurements, equal volumes of conditioned medium from all groups were ultracentrifuged, and recovered EV pellets were resuspended in the same final volume. The recovered EV fractions were not re-quantified by NTA after ultracentrifugation; therefore, the exact number of EV particles used in the ferritin assay and equivalence of post-ultracentrifugation EV inputs could not be verified.

#### MRI data acquisition and image analysis

High-resolution 3D T1-weighted images were acquired using sagittal magnetization-prepared rapid gradient echo acquisition sequence. Key parameters included: TE/TR/TI = 2.0/2000/880 ms, flip angle = 8°, voxel size (AP×RL×SI) = 1×1×1 $mm^3$, FOV (AP×RL×SI) = 240×208×256 $mm^3$, and acceleration factor = 2. For QSM acquisition, a 3D axial multi-echo gradient-echo sequence was implemented with the following parameters: TE1/TE2/TE3/TE4/TR = 6.7/13.4/20.1/26.8/32.0 ms, flip angle = 18°, voxel size (AP×RL×SI) = 0.9×0.9×0.9 $mm^3$, FOV (AP×RL×SI) = 230×208×158 $mm^3$ and acceleration factor = 4.

Left and right SNc regions of interest were defined on T1-weighted MRI using the California Institute of Technology CIT168 atlas and co-registered to the QSM magnitude image. Multiecho magnitude and phase images were processed using the QSMbox toolbox (https://gitlab.com/acostaj/QSMbox) with the multiscale dipole inversion algorithm.[5] The brain mask was derived from the T1-weighted image and registered to QSM space. The susceptibility map was normalized to cerebrospinal fluid values prior to conducting ROI statistical analysis in QSM.

#### Cell culture, transfection and treatments

SH-SY5Y cells (CL-0208, Procell, Wuhan, China) were cultured in Dulbecco’s modified Eagle medium supplemented with 10% fetal bovine serum (FBS) at 37 ℃ under 5% CO2. α-Syn was overexpressed using pCMV-tag-2b-SNCA-HA or pCMV3-SNCA-His plasmids. Ferritin was overexpressed using a human FTH1 expression plasmid (MH01945, Mailgene) based on the pCMV-MCS-3×FLAG vector. To model α-syn pathology, cells were treated with α-syn aggregates (ab218819, Abcam, Cambridge, UK) or PD substantia nigra homogenate for 24 h. Control groups included vector plasmid, phosphate buffered saline (PBS), and substantia nigra homogenates from non-PD controls.

To compare aggregate-reactive α-syn across the experimental conditions, the treated cells were washed, and equal amounts of cellular protein were separated by NativePAGE and immunoblotted with MJFR14 (ab209538, Abcam, Cambridge, UK).

After 21 h of cultivation in standard medium, cells were switched to FBS-free medium for another 3 h. The FBS-free conditioned medium (CM) was collected for nanoscale flow cytometry, electrochemiluminescence, and NTA analysis.

For electrochemiluminescent ferritin measurements, equal volumes of CM from all groups were ultracentrifuged, and recovered EV pellets were resuspended in the same final volume. The recovered EV fractions were not re-quantified by NTA after ultracentrifugation; therefore, the exact number of EV particles used in the ferritin assay could not be determined.

To study ferritin stability and degradation pathways, cells with or without α-syn overexpression were treated with cycloheximide (Chx, S7418, Selleckchem), a protein synthesis inhibitor, or MG132 (S26189, Selleckchem), a proteasome inhibitor. Ubiquitin was overexpressed using a pcDNA3.1-His-HA-Ub plasmid.

To knock down Itch, SH-SY5Y Cells were transfected with 100 nM of Itch siRNA or control siRNA (GenePharma RNAi, Shanghai, China) using jetPRIME reagent (Polyplus Transfection, Strasbourg, France), following the manufacturer’s instructions. The forward primer sequence for Itch siRNA is 5′-GCUGUUGUUUGCCAUAGAATT-3′, and the reverse primer sequence is 5′-UUCUAUGGCAAACAACAGCTT-3′.

#### Detection of $Fe^{2+}$

FerroOrange (36104S, Cell Signaling Technology, MA, United States) was used to measure intracellular $Fe^{2+}$ according to the manufacturer’s protocol. The SH-SY5Y cells were either transfected with α-syn plasmid, exposed to α-syn aggregates, or treated with PD substantia nigra homogenate for 24 h and stained with 1 μM FerroOrange for 30 min at 37 ℃. Images were then acquired using a fluorescence microscope. For rescue experiments, Ferritin was overexpressed in SH-SY5Y cells overexpressing α-syn or exposed to α-syn aggregates. Cells were then stained with 1 μM FerroOrange for 30 min at 37°C, followed by fluorescence microscopy.

#### Immunofluorescence staining

For cellular immunofluorescence, SH-SY5Y cells were fixed with methanol (15 min), permeabilized with 1% Triton X-100 (15 min), and blocked with blocking buffer (P0260, Beyotime, China; 1 h, room temperature). Cells were then incubated with primary antibodies diluted in antibody dilution buffer (P0262, Beyotime, China; 4℃, overnight) including: anti-α-syn (1:200, AB_398107, BD Biosciences, USA), anti-ferritin (1:200, NB 600-920, Novus Biologicals, USA) and anti-α-syn Phospho (Ser129) (1:200, 825701, BioLegend, CA, USA). After washing, cells were incubated with species-appropriate secondary antibodies conjugated to Alexa Fluor 488 (1:500, ab150077, Abcam, Cambridge, UK) or Alexa Fluor 594 (1:500, ab150080, Abcam, Cambridge, UK) for 1 h at RT. Nuclei were counterstained with DAPI, and images were acquired using an LSM 710 confocal microscope (Carl Zeiss, Germany).

For tissue immunofluorescence, 5-μm-thick OCT-embedded midbrain and cortical sections from three non-PD controls and one PD patient were processed identically to cellular staining. Tissue sections were immunolabeled with anti-α-syn-aggregates (1:200, ab209538 [clone MJFR14], Abcam, Cambridge, UK) and anti-ferritin (1:200, sc-376594, Santa Cruz Biotechnology, CA, United States) antibodies, followed by the same secondary antibody detection protocol. To assess antibody specificity, control sections were incubated with secondary antibody alone after the blocking step.

#### Quantitative real-time PCR analysis

For cDNA synthesis, 1 μg of total RNA was reverse transcribed using the GoScript Reverse Transcription System (A3500, Promega, USA). Quantitative PCR was performed using PowerUp SYBR Green Master Mix (Applied Biosystems). All reactions were performed in technical triplicates. Ferritin mRNA expression levels were normalized to GAPDH and quantified using the comparative $\Delta\Delta Ct$ method ($2^{-\Delta\Delta Ct}$). The following primers were used: Ferritin, heavy polypeptide 1 forward: 5′-CCCCCATTTGTGTGACTTCAT-3′, ferritin, heavy polypeptide 1 reverse: 5′-GCCCGAGGCTTAGCTTTCATT-3′; GAPDH forward: 5′-TTGGCTACAGCAACAGGGTG-3′; GAPDH reverse: 5′-GGGGAGATTCAGTGTGGTGG-3′.

### Supplementary figures

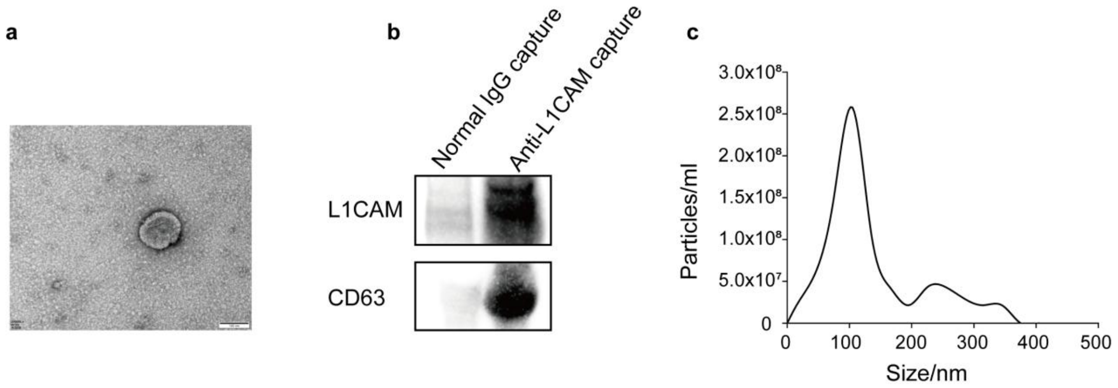


**Supplementary Fig. 1 Characterization of NDEVs in human plasma.** (**a**) TEM image of the immunoprecipitated NDEV from plasma. Scale bar = 100 nm. (**b**) Western blotting analysis showing expression of CD63 and L1CAM in the EVs immunoprecipitated from human plasma using the anti-L1CAM antibody or the IgG isotype control. (**c**) The size and distribution of isolated NDEVs analyzed by nanoparticle tracking analysis.

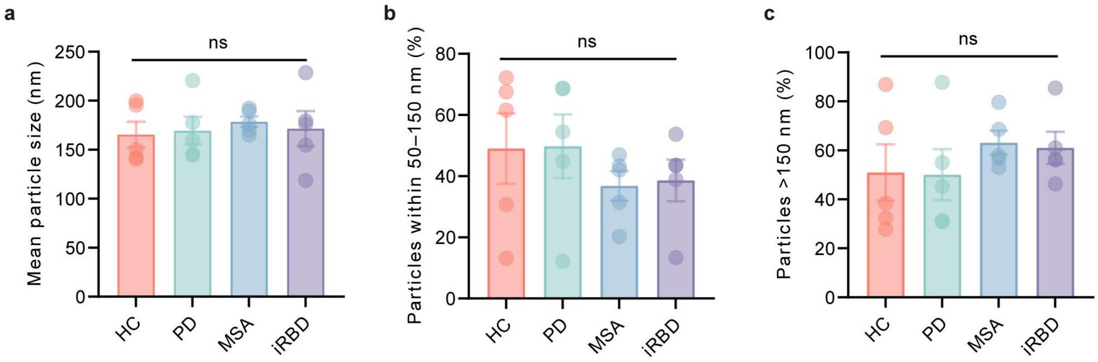


**Supplementary Fig. 2 NTA characterization of L1CAM-positive extracellular vesicles across clinical groups.** NTA was performed in a representative subset from each group (HC, PD, MSA, and iRBD; n = 5 per group). (a) Mean particle size. (b) Percentage of 50–150 nm particles. (c) Percentage of particles >150 nm. Data are presented as mean ± SEM with individual values shown. No statistically significant differences were detected among the four groups. HC, healthy control; PD, Parkinson’s disease; MSA, multiple system atrophy; iRBD, isolated rapid eye movement sleep behavior disorder; ns, not significant.

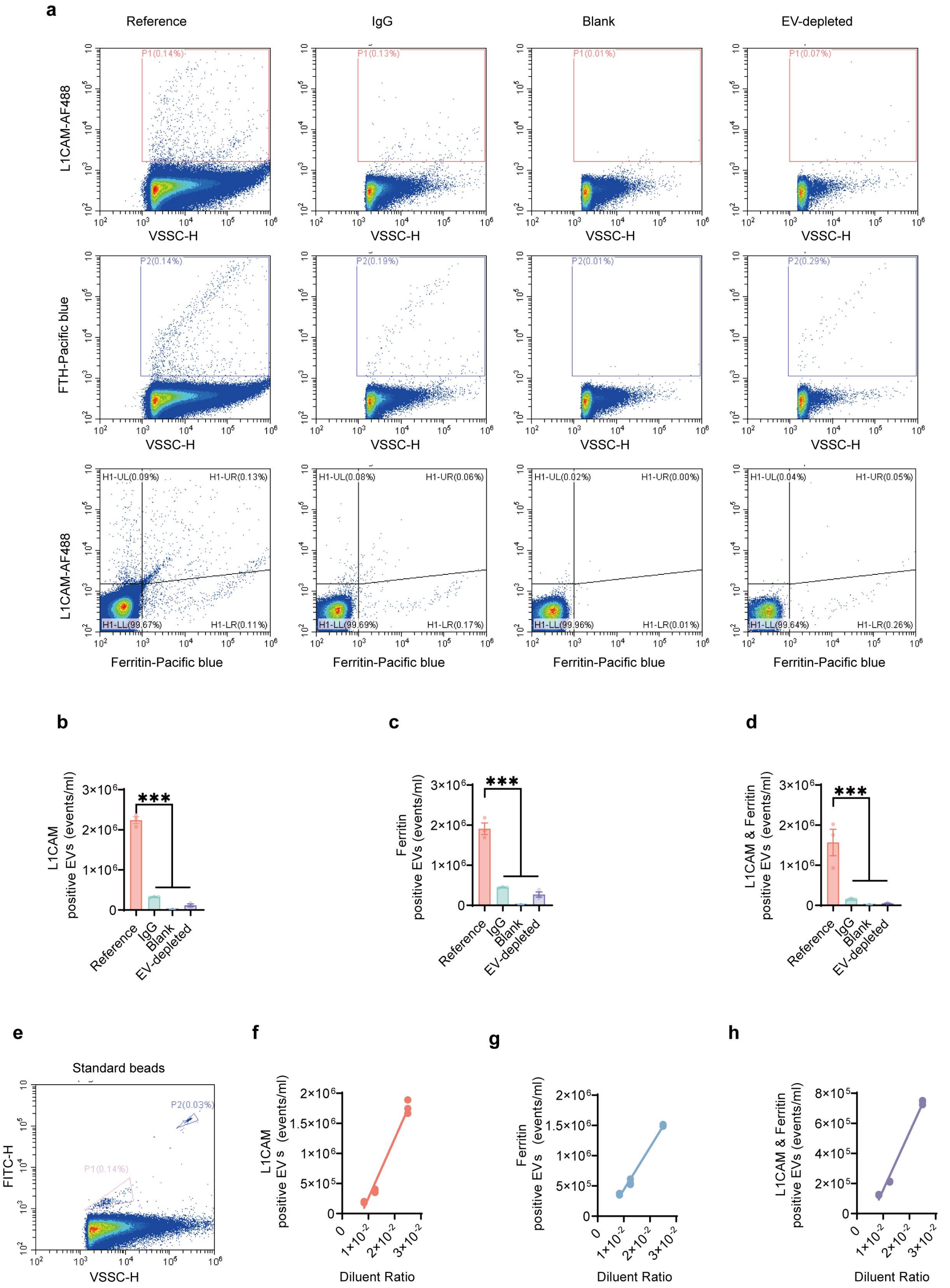



**Supplementary Fig. 3 Nanoscale flow cytometry analysis of plasma EVs. (a) Representative gating strategy for NDEVs, FEVs, and NDFEVs in reference plasma.** (b-d) NDEV (b), FEV (c), and NDFEV (d) concentrations in reference plasma, IgG isotype controls, and EV-depleted plasma. (e) Standard fluorescent beads.

(f-h) NDEV (f), FEV (g), and NDFEV (h) concentrations across serial reference-plasma dilutions. Data are presented as mean ± SEM. ***$P < 0.001$.

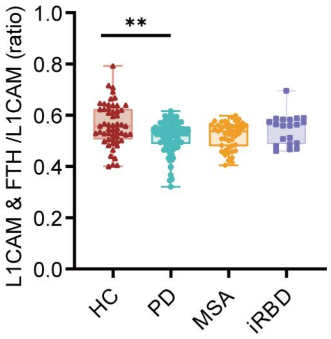


**Supplementary Fig. 4. Proportion of NDFEVs among NDEVs across the clinical groups.** The NDFEV/NDEV ratio was calculated for each participant by dividing the concentration of $L1CAM^+$/ferritin heavy chain $(FTH)^+$ EVs by the total concentration of $L1CAM^+$ EVs. The ratio was significantly lower in patients with PD than in HCs ($P = 0.0037$), whereas no other pairwise comparisons were significant after multiple-comparison correction. Boxes represent the interquartile range, horizontal lines indicate the median, and individual data points are shown. ** $P < 0.01$. HC, healthy control; PD, Parkinson’s disease; MSA, multiple system atrophy; iRBD, isolated rapid eye movement sleep behavior disorder. Kruskal-Wallis test (Dunn’s).

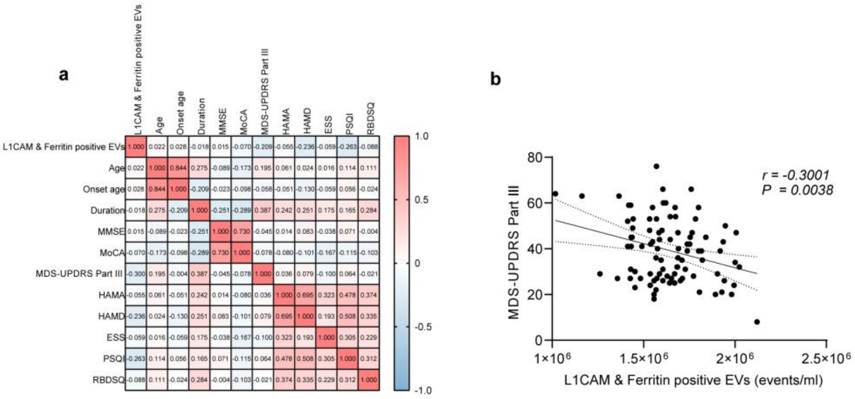



**Supplementary Fig. 5 Correlations between NDFEV concentrations and demographic and clinical characteristics in PD.** (**a**) Correlations between plasma NDFEV concentrations and assessed demographic and clinical variables. (**b**) Correlation between plasma NDFEV concentrations and MDS-UPDRS Part III scores. MDS-UPDRS Part III, Movement Disorder Society-Unified Parkinson’s Disease Rating Scale Part III; MMSE, Mini-Mental State Examination; MoCA, Montreal Cognitive Assessment; HAMD, Hamilton Depression Scale; HAMA, Hamilton Anxiety Scale; ESS, Epworth Sleepiness Scale; PSQI, Pittsburgh Sleep Quality Index; RBDSQ, REM Sleep Behavior Disorder Screening Questionnaire.

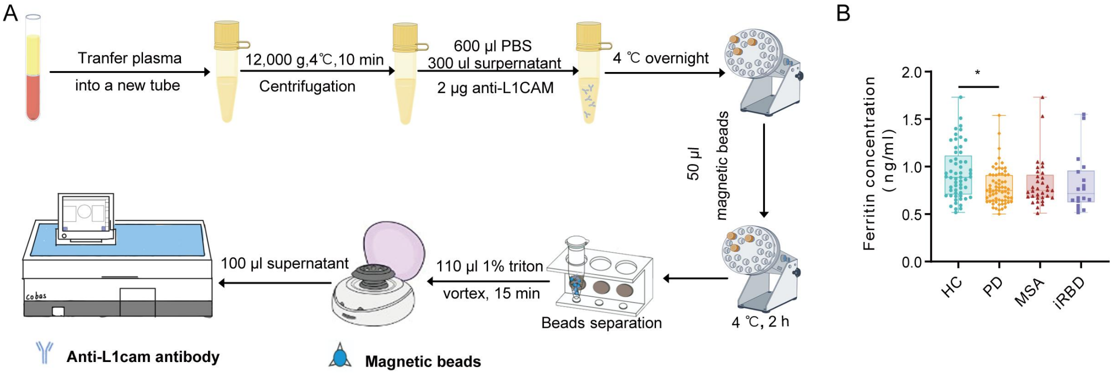


**Supplementary Fig. 6 Ferritin concentrations in L1CAM-enriched EV preparations.** (**a**) Workflow for L1CAM-positive EV enrichment and ferritin quantification. (**b**) Ferritin concentrations in L1CAM-enriched EV preparations from PD, MSA, iRBD, and HCs. Boxes represent the interquartile range, horizontal lines indicate medians, and whiskers extend to minimum and maximum values. PD, Parkinson’s disease; MSA, multiple system atrophy; iRBD, isolated REM sleep behavior disorder; HCs, healthy controls. $*P < 0.05$.

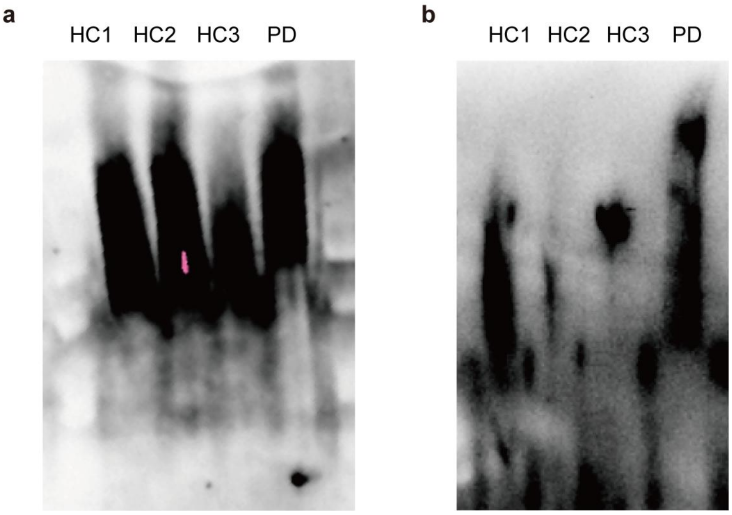


**Supplementary Fig. 7 Aggregate-reactive α-syn in PBS-soluble and SDS-soluble substantia nigra fractions.** (a) Immunoblotting of PBS-soluble fractions from three non-PD controls (HC1-HC3) and one pathology-confirmed PD patient using an aggregate-selective α-syn antibody. (b) Immunoblotting of the corresponding SDS-soluble fractions.

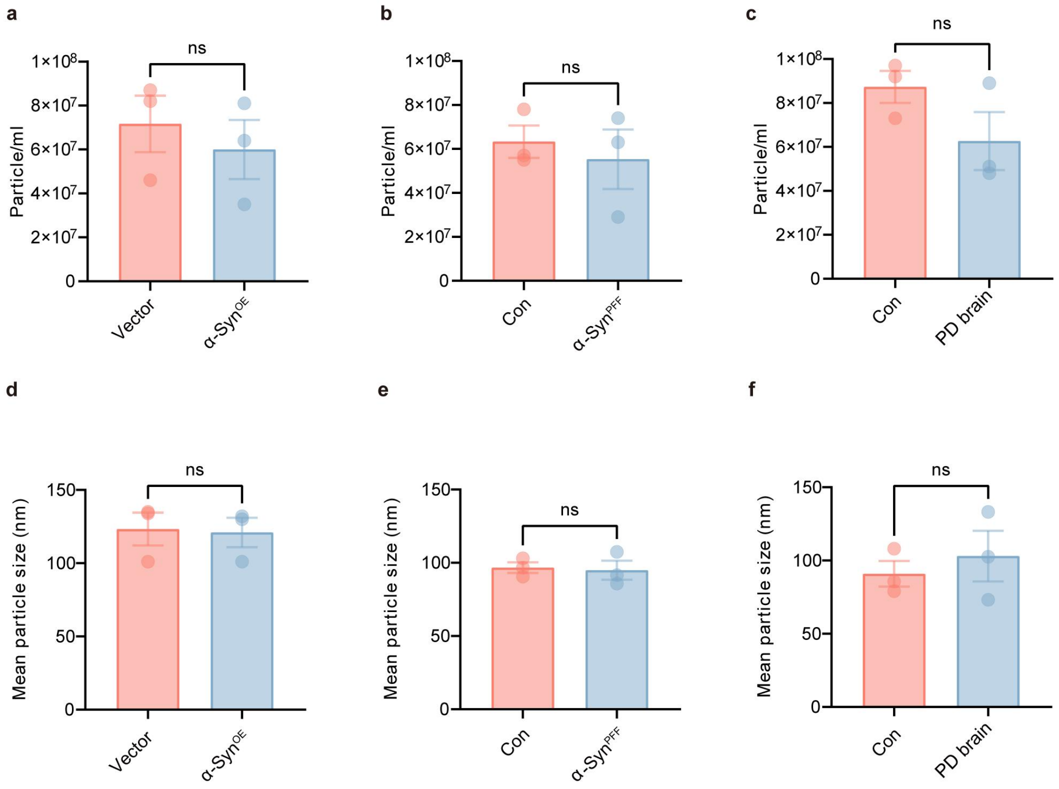


**Supplementary Fig. 8 NTA characterization of particles in conditioned medium from SH-SY5Y cells.** Particle concentrations were measured in conditioned medium from SH-SY5Y cells overexpressing α-syn and vector controls (a), cells exposed to α-syn aggregates and corresponding controls (b), and cells treated with PD substantia nigra homogenates and corresponding controls (c). Mean particle sizes are shown in panels d-f. No statistically significant differences in particle concentration or mean particle size were detected between treatment and respective control groups. Data are presented as mean ± SEM with individual values shown; $n = 3$ independent biological experiments. ns, not significant.

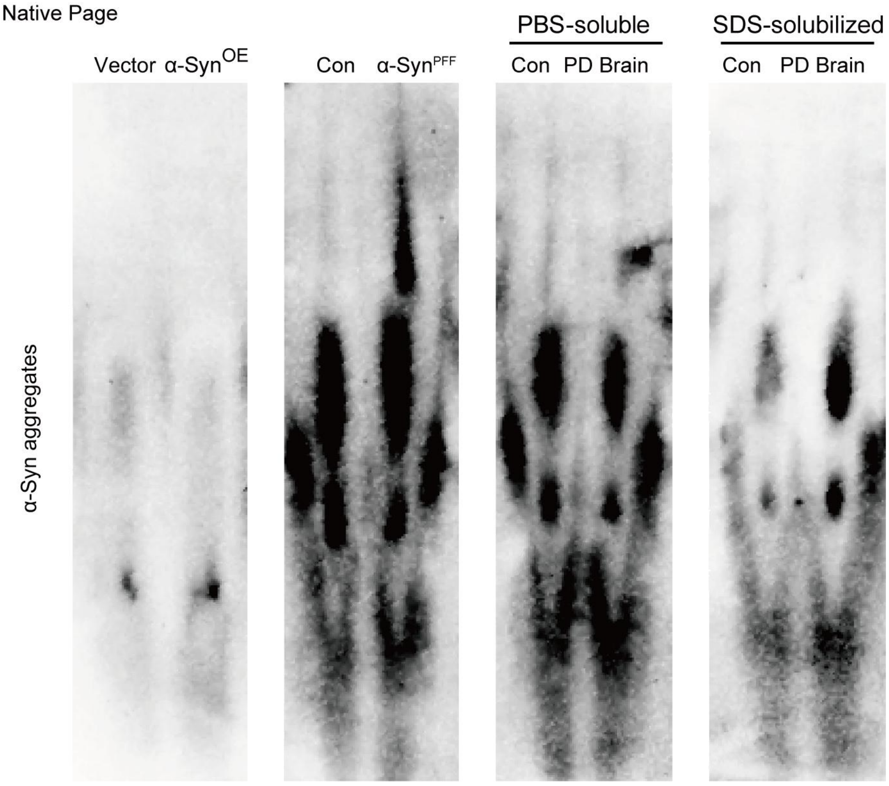


**Supplementary Fig. 9. Aggregate-reactive α-syn in SH-SY5Y cells following different α-syn perturbations.** Representative MJFR14 native immunoblot showing cells subjected to empty-vector or α-syn overexpression; PBS or commercial α-syn aggregate (100 nM) treatment; non-PD or PD PBS-soluble substantia nigra fractions; and non-PD or PD SDS-soluble substantia nigra fractions. Aggregate-reactive signals were increased following exposure to commercial α-syn aggregates and the PD SDS-soluble fraction, whereas no clear PD-specific increase was observed following exposure to the PBS-soluble fraction.

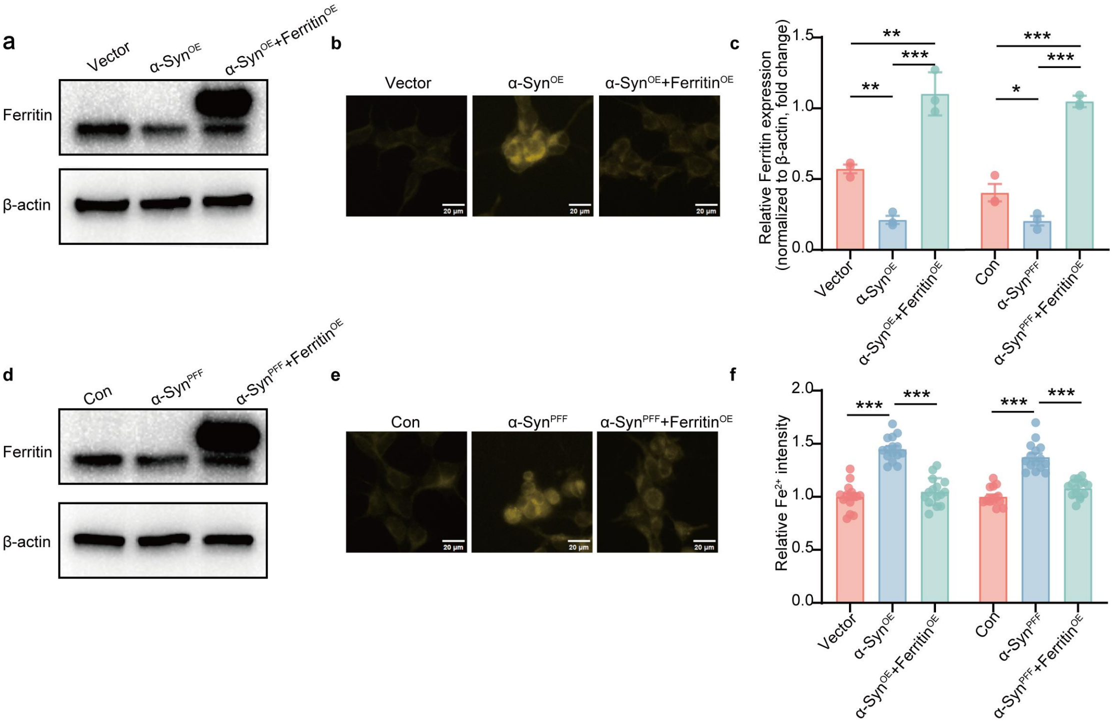


**Supplementary Fig. 10 Ferritin overexpression attenuates α-syn-associated intracellular $Fe^{2+}$ accumulation.** (a, d) Western blotting analysis of ferritin expression in SH-SY5Y cells overexpressing α-syn (a) or exposed to α-syn aggregates (d), with or without ferritin overexpression for 24 hours. (b, e) Representative FerroOrange staining images of SH-SY5Y cells overexpressing α-syn (b) or exposed to α-syn aggregates(e), with or without ferritin overexpression. (c) Quantification of the ferritin levels of in SH-SY5Y cells overexpressing α-syn or exposed to α-syn aggregates, with or without ferritin overexpression. $n = 3$ independent biological experiments. β-actin was used as an internal control. (f) Quantification of the relative $Fe^{2+}$ intensity in SH-SY5Y cells fluorescence intensity in overexpressing α-syn or exposed to α-syn aggregates,with or without ferritin overexpression. $n = 15$ SH-

SY5Y cells from 3 independent biological experiments. Scale bars = 20 μm. Data are presented as means ± SEM. $*P < 0.05$, $**P < 0.01$ and $***P < 0.001$.

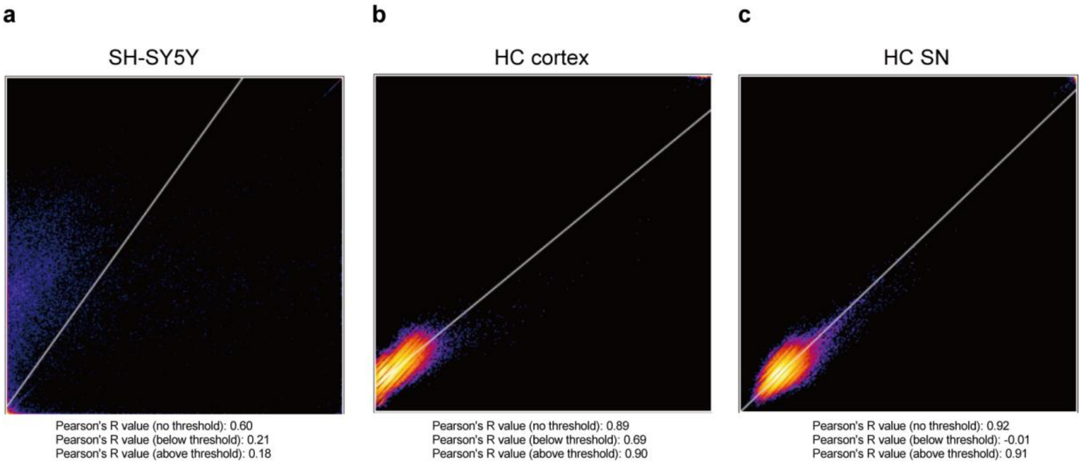


**Supplementary Fig. 11 Co-localization** analysis of ferritin and α-syn in SH-SY5Y cells (**a**), cerebral cortical sections (b), and midbrain sections from healthy controls (**c**).

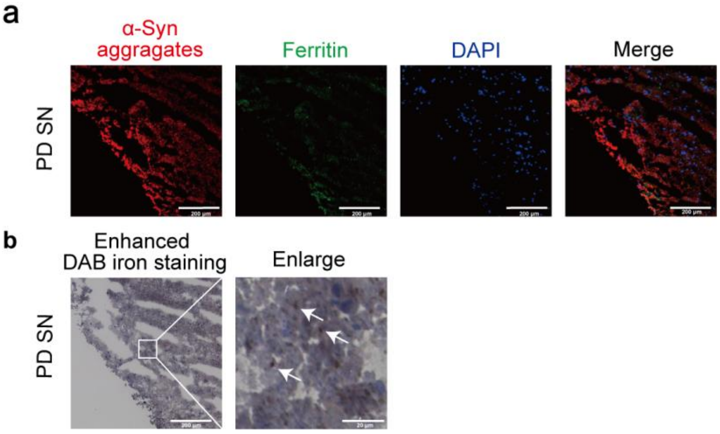


**Supplementary Fig. 12 α-Syn aggregates, ferritin immunoreactivity, and iron deposition in adjacent serial substantia nigra sections from a pathology-confirmed PD patient.** (a) Representative fluorescence images showing aggregated α-syn (red; MJFR14), ferritin (green), and DAPI-stained nuclei (blue). Regions with abundant aggregated α-syn exhibited relatively weak ferritin immunoreactivity. (b) Enhanced DAB iron staining of an adjacent serial section showing spatially corresponding iron deposits. The boxed region is shown at higher magnification, and arrows indicate focal deposits. Images were obtained from one pathology-confirmed PD patient. Scale bars = 200 μm in low-magnification images and 20 μm in the enlarged image.

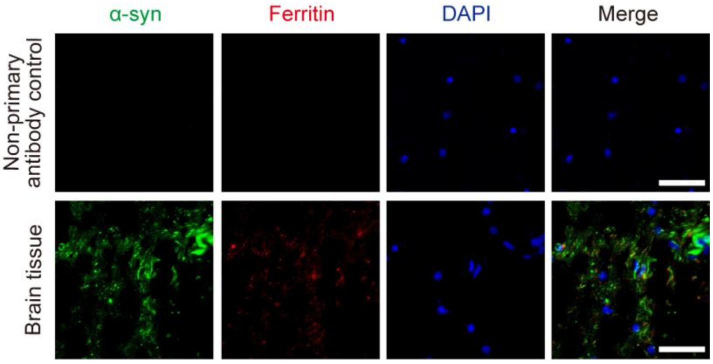


**Supplementary Fig. 13 Antibody-specificity controls for α-syn and ferritin staining in brain sections.** Scale bar = 50 μm.

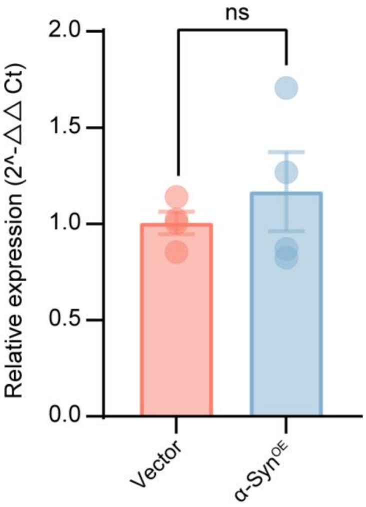


**Supplementary Fig. 14 qPCR analysis of ferritin expression in SH-SY5Y cells 24 h after transfection with α-syn or empty-vector plasmid.**

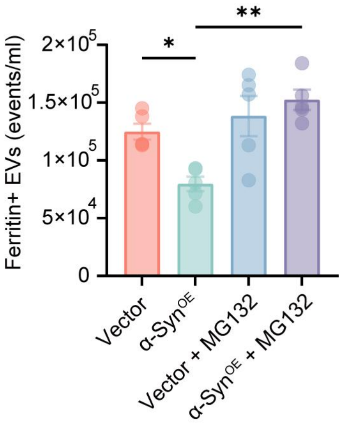


**Supplementary Fig. 15 Effect of proteasome inhibition on ferritin-positive EV concentrations in conditioned medium from α-syn-overexpressing SH-SY5Y cells.** Cells transfected with empty vector or the α-syn overexpression plasmid were treated with or without MG132 (10 μM). Ferritin-positive EV concentrations were quantified by nanoscale flow cytometry. α-Syn overexpression reduced Ferritin-positive EV concentrations, whereas MG132 attenuated this reduction. Data are presented as mean ± SEM with individual values shown; $n = 5$ independent biological experiments. *$P < 0.05$ and **$P < 0.01$.

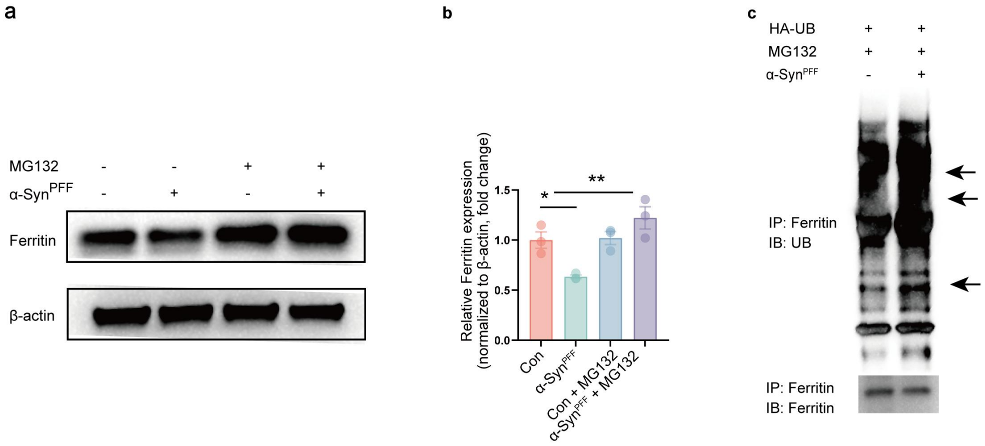



**Supplementary Fig. 16 α-Syn aggregates promote ferritin ubiquitination and proteasome-dependent ferritin degradation.** (a, b) Ferritin expression in SH-SY5Y cells exposed to α-syn aggregates with or without MG132 (10 μM) for 24 h, with corresponding quantification; $n = 3$ independent biological experiments. (c) Co-immunoprecipitation analysis of ferritin ubiquitination in SH-SY5Y cells with or without exposed to α-syn aggregates in the presence of HA-ubiquitin and MG132 (10 μM). Data are presented as means ± SEM. $*P < 0.05$ and $**P < 0.01$.

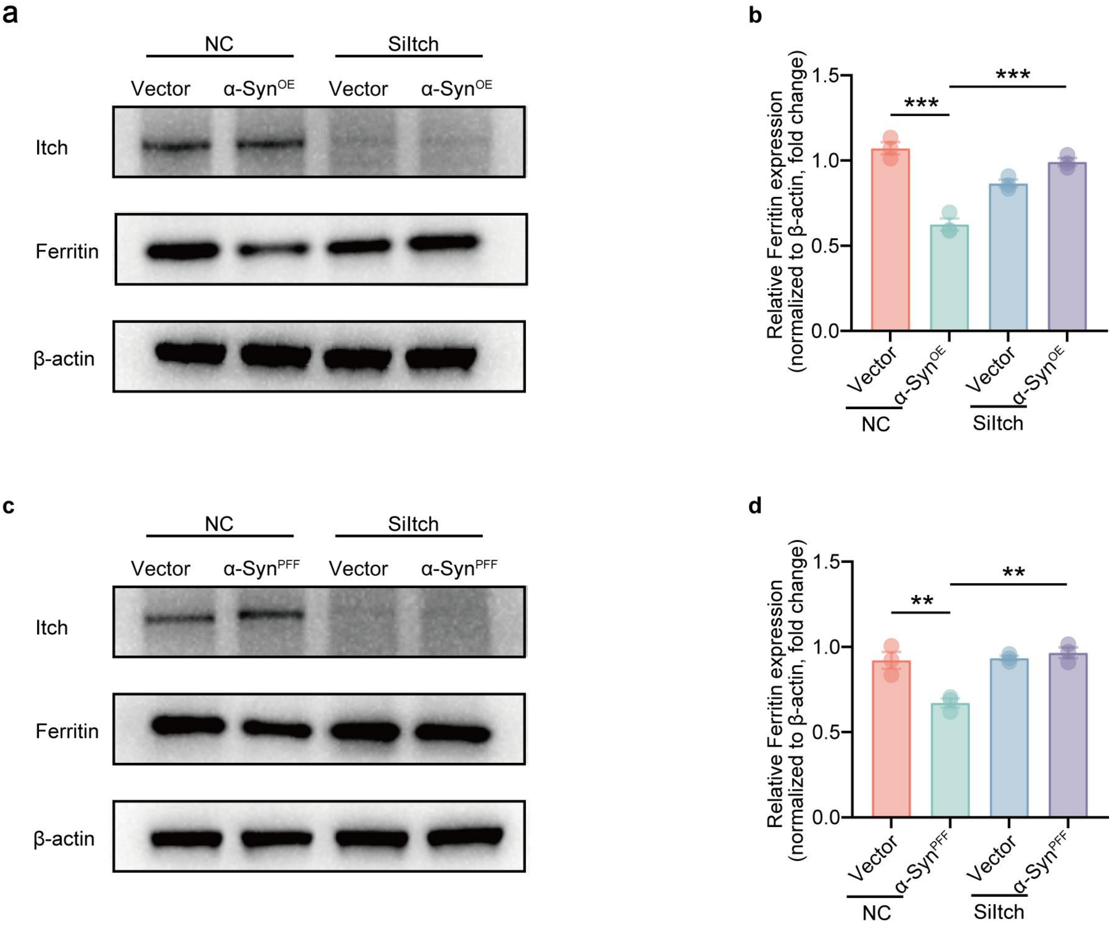


**Supplementary Fig. 17 Knockdown of Itch attenuates α-syn-induced ferritin reduction.** Western blotting analysis of Itch and ferritin expression in SH-SY5Y cells transfected with control siRNA or Itch siRNA for 24 h, followed by α-syn overexpression for an additional 24 h, with corresponding quantification of ferritin expression. (c, d) Western blotting analysis of Itch and ferritin expression in SH-SY5Y cells transfected with control siRNA or Itch siRNA for 24 h, followed by exposure to α-syn aggregates for an additional 24 h, with corresponding quantification of ferritin expression. β-actin was used as an internal control. $n = 3$ independent biological experiments. Data are presented as means ± SEM. **$P < 0.01$ and ***$P < 0.001$.

### Supplementary tables

#### Supplementary Table 1 Demographic and clinical characteristics of participants

| Characteristics | PD (n = 100) | MSA (n = 49) | iRBD (n = 20) | HCs (n = 60) | *P* value |
| --- | --- | --- | --- | --- | --- |
| Sex (F/M) | 55/45 | 28/21 | 8/12 | 38/22 | 0.327[a] |
| Age (year) | 64 (42-80) | 59 (48-72) | 65 (51-79) | 60 (48-83) | 0.064[b] |
| NDEVs ($10^6$ events/mL) | 3.08 (1.35-5.29) | 3.47 (2.96-4.41) | 3.11 (2.13-4.17) | 3.36 (2.00-4.72) | < 0.001[b] |
| FEVs ($10^6$ events/mL) | 5.84 (2.80-7.17) | 5.97 (5.36-6.83) | 5.53 (3.71-7.09) | 5.75 (4.29-8.63) | 0.014 [b] |
| NDFEVs ($10^6$ events/mL) | 1.60 (0.99-2.12) | 1.85 (1.50-2.57) | 1.69 (1.09-2.40) | 1.88 (1.41-2.54) | < 0.001[b] |
| Disease duration (y) | 5 (0.5-20) | 2 (0.5-7) | 4 (1-10) | N/A | < 0.001[b] |
| MDS-UPDRS III | 37.5 (8-76) | 32 (12-89) | 1.5 (0-7) | N/A | < 0.001[b] |
| MMSE | 28 (14-30) | 26 (16-30) | 29 (23-30) | 29 (24-30) | < 0.001[b] |
| MoCA | 23 (5-30) | 22 (10-29) | 25 (11-28) | 24 (15-30) | 0.048[b] |
| HAMD | 7 (0-28) | 6 (0-28) | 7.5 (2-20) | N/A | 0.0885[b] |
| HAMA | 7 (0-26) | 7 (0-17) | 6 (0-15) | N/A | 0.010[b] |
| ESS | 3 (0-22) | 1 (0-13) | 3 (0-8) | N/A | 0.075[b] |
| PSQI | 7 (1-17) | 6 (1-18) | 6 (2-10) | N/A | 0.856[b] |
| RBDSQ | 3 (0-12) | 5 (0-10) | 7 (2-10) | N/A | 0.028[b] |

PD, Parkinson’s disease; MSA, multiple system atrophy; iRBD, isolated REM sleep behavior disorder; HCs, healthy controls; NDEVs, neuron-derived extracellular vesicles; FEVs, ferritin-containing extracellular vesicles; NDFEVs, neuron-derived ferritin-containing extracellular vesicles; MDS-UPDRS Part III, Movement Disorder Society-Unified Parkinson’s Disease Rating Scale Part III; MMSE, Mini-Mental State Examination; MoCA, Montreal Cognitive Assessment; HAMD, Hamilton Depression Scale; HAMA, Hamilton Anxiety Scale; ESS, Epworth Sleepiness Scale; PSQI, Pittsburgh Sleep Quality Index; RBDSQ, REM Sleep Behavior Disorder Screening Questionnaire. N/A, not available.

[a]Chi-squared test

[b]Kruskal-Wallis test

Data are presented as median (range).

### Supplementary Table 2 Demographic and clinical characteristics of participants

| Characteristics | PD (n = 67) | MSA (n = 33) | iRBD (n = 18) | HCs (n = 57) | *P* value |
|---|---|---|---|---|---|
| Sex (F/M) | 36/31 | 20/13 | 12/6 | 36/21 | 0.147[a] |
| Age (year) | 64 (44-80) | 60 (46-71) | 65 (51-79) | 61 (48-83) | 0.113[b] |
| Ferritin concentration (ng/ml) | 0.749 (0.5-1.54) | 0.749 (0.51-1.73) | 0.717 (0.518-1.55) | 0.888 (0.518-1.73) | 0.011[b] |
| Disease duration (y) | 5 (0.5-20) | 3 (0.5-7) | 4 (1-10) | N/A | 0.002[b] |
| MDS-UPDRS Part III | 36 (8-66) | 36 (13-89) | 0.5 (0-7) | N/A | < 0.001[b] |
| MMSE | 28 (14-30) | 26 (16-30) | 29 (23-30) | 29 (24-30) | < 0.001[b] |
| MoCA | 23 (5-30) | 22 (10-29) | 22 (11-28) | 25 (15-30) | 0.084[b] |
| HAMD | 7 (0-28) | 6 (0-28) | 5.5 (2-14) | N/A | 0.707[b] |
| HAMA | 7 (0-26) | 6 (0-17) | 4 (0-12) | N/A | 0.433[b] |
| ESS | 3 (0-22) | 1 (0-9) | 3 (0-8) | N/A | 0.068[b] |
| PSQI | 7 (0-17) | 6 (1-18) | 7 (2-10) | N/A | 0.228[b] |
| RBDSQ | 3 (0-12) | 5 (0-10) | 7 (2-10) | N/A | 0.048[b] |

PD, Parkinson’s disease; MSA, multiple system atrophy; iRBD, isolated REM sleep behavior disorder; HCs, healthy controls; MDS-UPDRS Part III, Movement Disorder Society-Unified Parkinson’s Disease Rating Scale Part III; MMSE, Mini-Mental State Examination; MoCA, Montreal Cognitive Assessment; HAMD, Hamilton Depression Scale; HAMA, Hamilton Anxiety Scale; ESS Epworth Sleepiness Scale; PSQI, Pittsburgh Sleep Quality Index; RBDSQ, REM Sleep Behavior Disorder Screening Questionnaire. N/A, not available.

[a]Chi-squared test

[b]Kruskal-Wallis test

Data are presented as median (range).

### Supplementary Table 3 Demographic and clinical characteristics of participants

| Characteristics | PD (n = 56) | HCs (n = 40) | *P* value |
| --- | --- | --- | --- |
| Sex (F/M) | 33/23 | 26/14 | 0.671[a] |
| Age (y) | 63.04 ± 8.09 | 62.40 ± 7.50 | 0.696[b] |
| QSM value of SNc | 0.0698 ± 0.0378 | 0.0437 ± 0.03713 | 0.001[b] |
| Disease duration (y) | 5 (0.5-20) | N/A | N/A |
| MDS-UPDRS Part III | 40 (11-76) | N/A | N/A |
| MMSE | 28 (17-30) | 28 (24-30) | 0.099[c] |
| MoCA | 23 (10-29) | 24 (15-30) | 0.757[c] |
| HAMD | 9 (2-28) | N/A | N/A |
| HAMA | 10 (1-26) | N/A | N/A |
| ESS | 4 (0-22) | N/A | N/A |
| PSQI | 8 (3-17) | N/A | N/A |
| RBDSQ | 3 (0-12) | N/A | N/A |

PD, Parkinson’s disease; HCs, healthy controls; QSM, quantitative susceptibility mapping; MDS-UPDRS Part III, Movement Disorder Society-Unified Parkinson’s Disease Rating Scale Part III; MMSE, Mini-Mental State Examination; MoCA, Montreal Cognitive Assessment; HAMD, Hamilton Depression Scale; HAMA, Hamilton Anxiety Scale; ESS Epworth Sleepiness Scale; PSQI, Pittsburgh Sleep Quality Index; RBDSQ, REM Sleep Behavior Disorder Screening Questionnaire. N/A, not available.

[a] Chi-squared test

[b] Two-sample *t*-test

[c] Mann–Whitney test

Data are presented as median (range) or mean ± SD.

### Supplementary Table 4 Results of molecular docking.

| Receptor | Ligand | Binding energy (kcal/mol) | Interface area ($Å^2$) | Hydrogen bonds (FTH1: α-Syn) |
| --- | --- | --- | --- | --- |
| FTH1 | α-Syn | -29.0 | 2224.5 | TYR 40: PHE 4 |
| | | | | ARG 62: LYS 10 |
| | | | | ASN 73: LYS 21 |
| | | | | SER 7: LYS 32 |
| | | | | HIS 127: GLN 62 |
| | | | | ASN 138: VAL 70 |
| | | | | GLU 66: VAL 15 |
| | | | | LYS 67: LYS 21 |
| | | | | GLU 66: LYS 21 |
| | | | | ASN 73: VAL 26 |
| | | | | LEU 168: SER 87 |
| | | | | THR 173: ILE 88 |
